# Re-evaluating hyperspectral water-stress classification in sweet cherry (*Prunus avium*) and pear (*Pyrus*) seedlings

**DOI:** 10.64898/2026.12.21.775840

**Authors:** Yanying An, Wei Jiang, Ran Wang, Hao Liang

## Abstract

Hyperspectral time-courses are increasingly used to detect water stress in seedlings, yet small, repeatedly imaged cohorts are prone to optimistic evaluation. We re-evaluated classification of normal, drought and over-watered seedlings in sweet cherry (*Prunus avium*; 70 plants, days 2– 12) and pear (*Pyrus* sp.; 47 plants, days 1, 3 and 7) using one auditable sample table and fixed, plant-grouped five-fold splits across three seeds. A causally masked Transformer supervised at every date prefix achieved 88.1 ± 2.2% full-sequence accuracy in cherry and 85.1 ± 9.3% in pear, versus 81.9 ± 2.2% and 95.7 ± 2.1% for final-date supervision alone; loss-scaled and epoch-scaled controls gave 83.3–83.8% (cherry) and 94.3–95.7% (pear). Adding the cherry pre-treatment date reversed this ordering (79.0% versus 84.3%). Single-date spectral PCA+XGBoost reached 67.6–76.1% balanced accuracy in cherry and 60.1–84.4% in pear, whereas a local-descriptor network on spectrally derived visible images remained near chance on most dates. Multimodal fusion chosen on inner validation changed accuracy by −2.9 to +1.0 points (cherry) and −7.8 to −3.5 points (pear) relative to spectra alone. Supplementary controls showed pre-treatment group separability and calendar-date confounding in pear over-watering, indicating that post-treatment accuracy alone cannot quantify water stress.

**Highlight:** Under plant-grouped validation, post-treatment hyperspectral accuracy in cherry and pear seedlings does not consistently favour multi-position supervision or multimodal fusion, and pre-treatment group separation confounds stress detection.

## Introduction

Too little or too much water is among the most damaging abiotic constraints on crop production. Droughts and extreme heat have caused large losses of national cereal production in recent decades (Lesk et al. 2016†), drought lowers maize and wheat yields across environments (Daryanto et al. 2016†; Fahad et al. 2017†), and both droughts and floods are projected to become more frequent under warming (Dai 2013†; Hirabayashi et al. 2013†). Waterlogging, which saturates the root zone and deprives roots of oxygen, is likewise one of the main abiotic stresses that reduce yields worldwide (Kaur et al. 2020†; Topali et al. 2024). Under drought, plants close their stomata, which limits CO assimilation; a longer deficit adds non-stomatal limitations of photosynthesis, oxidative damage and slower leaf expansion (Flexas 2002†; Chaves et al. 2009†; Farooq et al. 2009†; Tardieu et al. 2011†; Zhu 2016†; Gupta et al. 2020†).

Under waterlogging, hypoxia shifts root respiration towards fermentation, lowers root hydraulic conductivity and stomatal conductance, reduces Rubisco activity and chlorophyll content, and can kill roots (Bailey-Serres & Voesenek 2008†; Voesenek & Bailey-Serres 2015†; Topali et al. 2024). Fruit trees are particularly exposed: an orchard stays on one site for many years, and the rootstocks on which most cultivars are grown differ widely in how they tolerate both stresses (Schaffer et al. 1992†; Topali et al. 2024; Wang et al. 2023).

Pear and sweet cherry are two of the economically most important temperate fruit trees in China. Pear is the third most important temperate fruit after grape and apple (Wu et al. 2013), China is reported to lead the world in pear area and output (Guo et al. 2025), and genome assemblies of Asian and European pears now support breeding (Wu et al. 2013; Wu et al. 2018†). Sweet cherry, one of the earliest-ripening deciduous fruits of northern China, was grown on more than 0.18 million ha in China, with about 0.7 million t of fruit, in 2016 (Li et al. 2024), and its high value has motivated genome resources for breeding (Shirasawa et al. 2017†; Wang et al. 2020†). Both crops are vulnerable to water extremes. Sweet cherry is sensitive to waterlogging, which can cause root rot, gummosis and tree death, and heavy rainfall has increased over the past four decades in more than half of the Chinese production regions (Wang et al. 2023); in pot experiments, waterlogging damaged sweet-cherry rootstocks, with Gisela 12 the most and Colt the least sensitive of five rootstocks (Wang et al. 2023). A preharvest water deficit lowered stem water potential, fruit weight and fruit size of sweet cherry in an orchard trial (Huerta-Mendoza et al. 2025). In pear, drought damages leaves of the widely used rootstock Pyrus betulaefolia and changes the expression of thousands of genes (Ma et al. 2024; Guo et al. 2025). Rootstock seedlings are raised in nurseries and pots where water is supplied plant by plant, and both under- and over-watering occur there. A non-destructive way to tell early whether a seedling is short of water or waterlogged would allow irrigation to be corrected before growth is lost, and this is the practical motivation for studying cherry and pear seedlings here.

Reflectance spectroscopy detects these changes through leaf water absorption near 970 and 1200 nm and in the short-wave infrared, through shifts of the red edge that follow chlorophyll loss, and through near-infrared changes in leaf structure (Carter 1993†; Gao 1996†; Penuelas et al. 1997†; Ceccato et al. 2001†; Gitelson et al. 2003†); leaf radiative-transfer models such as PROSPECT link these features to leaf water and pigment content (Jacquemoud & Baret 1990†), and narrow-band indices track photosynthetic efficiency (Gamon et al. 1992†).

Hyperspectral imaging (HSI) adds a spatial dimension and has become a standard close-range phenotyping tool (Mahlein 2016†; Lowe et al. 2017†; Paulus & Mahlein 2020†; Sarić et al. 2022†). It has followed drought responses of cereals and maize over time, in several studies before visible symptoms (Römer et al. 2012†; Behmann et al. 2014†; Ge et al. 2016†; Mohd Asaari et al. 2018†; Mertens et al. 2021†); it has estimated the water status of apple trees, grapevine, tomato, wheat and bean (Kim et al. 2011†; Rapaport et al. 2015†; Laroche-Pinel et al. 2024; Zhao et al. 2020; Bruning et al. 2019; Wong et al. 2023†) and the nitrate content of vegetables (Itoh et al. 2010), and it has been used to screen salt-stress tolerance (Moghimi et al. 2018†; Feng et al. 2020†); thermal imaging adds an indicator of stomatal closure (Gerhards et al. 2019†).

Studies published in 2025 and 2026 combined HSI or leaf spectra with machine and deep learning. Leaf reflectance separated drought levels in Rhamnus leptophylla, and a red to near-infrared ratio index changed within about five days of withholding water, before visible symptoms (Li et al. 2025b); a lightweight hybrid Transformer predicted drought-related physiological traits of tea cultivars from 397–1001 nm images (Li et al. 2025a); a network with generative augmentation and attention predicted leaf water potential of poplar seedlings from 394–1001 nm reflectance (Gong et al. 2026); a CNN on machine-learning-optimised indices classified six stress levels from a spectral library (Poornima & Edward 2025); and combined reflectance and fluorescence imaging separated drought-treated lettuce within days of treatment (Kandpal et al. 2026†). On fruit-tree seedlings, our group used HSI texture of apple leaves under dry, normal and over-watered regimes (An & Wang 2024†) and a dual-attention network on pear leaf spectra (An et al. 2026), and water-stress detection across apple, pear and cherry seedlings has also been reported (Hung 2026†).

Deep learning has become the main way to analyse plant images (LeCun et al. 2015†; Ubbens & Stavness 2017†; Kamilaris & Prenafeta-Boldú 2018†; Singh et al. 2018†; Jiang & Li 2020†; Murphy et al. 2024†) and hyperspectral cubes (Paoletti et al. 2019†; Hong et al. 2022†).

Because phenotyping platforms image the same plants repeatedly (Furbank & Tester 2011†; Fahlgren et al. 2015†; Neilson et al. 2015†; Tardieu et al. 2017†), recurrent and attention-based sequence models are used to classify time-courses (Hochreiter & Schmidhuber 1997†; Cho et al. 2014; Taghavi Namin et al. 2018†; Rußwurm & Körner 2020†; Sainte Fare Garnot et al. 2020†), and early-classification methods ask how soon a sequence can be labelled (Rußwurm et al. 2023†). Supervising a network at intermediate outputs, as in multi-task and deeply supervised training, can act as a regulariser (Caruana 1997†; Szegedy et al. 2015†). With few labelled plants, metric-based few-shot learners (Sung et al. 2018; Li et al. 2019; Wang et al. 2021†) have been applied to plant disease images (Argüeso et al. 2020†; Li & Chao 2021†), and combining modalities is a common route to higher accuracy (Kittler et al. 1998†; Ramachandram & Taylor 2017†; Baltrusaitis et al. 2019†). Two design questions follow for time-courses of seedlings: whether a sequence model should be supervised at every date prefix, and whether combining modalities helps.

Small, repeatedly imaged cohorts make such studies vulnerable to optimistic evaluation. When samples from one plant fall in both training and test sets, when the test set is used to choose the method, or when groups differ before treatment, accuracy can be inflated (Varma & Simon 2006†; Kaufman et al. 2012†; Roberts et al. 2017†; Ploton et al. 2020†; Kapoor & Narayanan 2023†). Several of the recent studies above evaluated models on random splits of samples (Li et al. 2025a; Gong et al. 2026; Poornima & Edward 2025; An et al. 2026), which does not by itself ensure that test samples come from plants not seen in training.

An earlier version of this work reported, on cherry and apple seedlings, that supervising a causally masked Transformer (Vaswani et al. 2017) at every prefix raised full-sequence accuracy from 60.6% to 77.6%, that a local-descriptor network (Li et al. 2019) was the strongest image classifier, and that fusion improved on the better single modality at most windows.

Review of that analysis identified evaluation choices that can inflate such results in small cohorts: sample counts that could not be regenerated from a single table, fold assignments that differed between modalities, fusion variants selected on outer test folds, single-run estimates, and no test of whether groups were already separable before treatment.

Here we repeat the analysis on cherry and on a pear seedling dataset that replaces the apple data, with these choices changed, and restrict the main analyses to post-treatment dates. The pear spectra were analysed before with a dual-attention residual dense network trained on an 80/20 split of leaf-level spectra (An et al. 2026). We ask two questions. Does multi-position supervision outperform final-date supervision when both are evaluated on identical plant-grouped splits and seeds? Does fusion improve on spectra alone when the fusion rule is chosen without access to the test plants? Pre-treatment measurements are kept as supplementary controls, because removing them from the analysis does not remove baseline differences between groups or the confounding of treatment with acquisition date. Apple results from the earlier version are not reused.

## Materials and methods

### 2.1 Plant material and experimental design

Cherry seedlings (approximately 20 leaves each, rootstock height ≈15 cm) were grown at the National Agricultural and Forestry Science and Technology Incubator Seedling Base (Zhucheng, China) in a 1:1 peat:vermiculite substrate, one seedling per pot, and moved to a greenhouse at Qingdao Agricultural University (≈23 °C, 95% relative humidity). After two weeks of establishment with uniform nutrient solution (N:P:K = 3.5:1:3.5), plants were assigned to normal watering (15 mL daily), drought (watering withheld) and over-watering (replenished daily to saturation). A target leaf of each plant was imaged on 20, 22, 24, 26, 28 and 30 October and 1 November. The first imaging date (20 October) was taken before the treatments diverged and is referred to as day 0 (pre-treatment); the remaining dates are days 2–12 after treatment. All three groups were imaged on every date. The main analyses use days 2–12 only; day 0 is used only in the supplementary pre-treatment controls (Supplementary Methods S1).

Pear plants were Qingzhen No. 3 rootstock seedlings grown in a greenhouse (14 h/10 h photoperiod, 24 °C, 60% relative humidity) in 1-L pots of peat and vermiculite (1:1) and assigned to the same three treatments, with about 30 plants per group (An et al. 2026). After 14 days of uniform watering at 15 mL per day, the rate that a preliminary 5–50 mL trial had found best, watering was stopped for the drought group, the over-watered group was kept in a tray with 1.5 cm of standing water refreshed daily, and the normal group continued at 15 mL per day (An et al. 2026). The fourth leaf from the bottom of each seedling was imaged between 9:00 and 11:00 (An et al. 2026). Normal and drought plants were imaged on 25 and 29 July (both before treatment; days −4 and 0) and on 30 July and 1, 3, 5 and 7 August (days 1, 3, 5, 7 and 9). Over-watered plants were treated earlier and imaged on 25, 27, 29 and 31 July and 2, 4 and 6 August (days 1–13). All three groups were imaged on 25 July (30 / 28 / 29 normal / drought / over-watered plants) and 29 July (30 / 30 / 29), but on those two dates the over-watered plants were at days 1 and 5 after treatment while the other groups were still untreated; on every other date only the over-watered group, or only the normal and drought groups, was imaged. Aligning the groups by days since treatment, as all analyses here do, therefore compares over-watered plants with normal and drought plants imaged on different calendar dates, and on the two shared dates the groups were at different treatment stages. Treatment stage and calendar date are thus not balanced across groups (Sect. 4.2). The pre-treatment dates (days −4 and 0) are used only in the supplementary controls.

Leaf chlorophyll (SPAD) was measured on separate physiology cohorts: 30 cherry plants per group on 11 dates from 20 October to 9 November (normal group only on 19 October), and pear plants from 24 July to 5 August, for which only group means were available in tabulated form. SPAD readings increase with leaf chlorophyll concentration but non-linearly, so they are used here as a relative measure (Uddling et al. 2007†; Ling et al. 2011†). A similar three-regime design had been used for apple seedlings in our earlier work (An & Wang 2024†).

### 2.2 Imaging system and sample table

Hyperspectral cubes were acquired with a Resonon PIKA L line-scan imager (300 channels, 381–1021 nm, 900 spatial pixels) against a black backdrop. For the image modality we used visible-band leaf images rendered from the hyperspectral cubes, not photographs from a separate camera: for pear, a true-colour composite of the 640, 550 and 460 nm bands (2–98% contrast stretch) masked to the segmented leaf; for cherry, leaf images extracted directly from the same hyperspectral cubes and supplied with the dataset. We therefore refer to this modality as spectrally derived visible images. The same imager and leaf-level acquisition were used in our earlier work on apple and pear seedlings (An & Wang 2024†; An et al. 2026), and acquisition and processing followed common close-range HSI workflows (Paulus & Mahlein 2020†; Sarić et al. 2022†).

All samples were drawn from one sample table that records, for every image or spectrum, the species, treatment, plant, leaf, repeat shot, calendar date, days since treatment, pre-treatment flag, spectrum source, image file, mask availability, pairing level, duplicate type and exclusion reason. Every count in this paper is computed from that table (Table 1). Cherry ROI spectra carry plant identifiers only, so cherry spectrum–image pairs are matched at plant-and-date level; pear spectra and images are matched leaf by leaf. Repeat shots of the same leaf (12 groups in pear) were averaged rather than counted as independent observations, and multiple leaves of one plant (19 groups) were averaged to one plant-day value (Sect. 2.4).

**Table 1.** Samples used in the main analysis, as computed from the auditable sample table.

| **Species** | **Paired spectrum–image records** | **Plants with every sequence date (normal / drought / over-water)** | **Sequence dates (days since treatment)** | **Excluded records** |
|---|---|---|---|---|
| Cherry | 505 | 70 (23 / 23 / 24) | 2, 4, 6, 8, 10, 12 | 32 spectra without image; 2 images without spectrum (24 Oct plant 1-1-14; 28 Oct plant 3-1-8, whose spectrum file was on the exclusion list) |
| Pear | 447 (leaf level) | 47 (10 / 10 / 27) | 1, 3, 7 | 2 repeat-shot images without spectrum; 1 image without leaf mask (3 Aug, 2-1-6-4) |

Per-date models use every plant imaged on that date (71–74 cherry plants per date; pear plants per date and group in Supplementary Table S2). Plants imaged on a given post-treatment date were not always the same plants: in pear, 7 drought plants were imaged on day 5 and 20 on day 9, but none of the day-9 drought plants was imaged on days 1, 3, 5 or 7. The pear sequence models therefore use days 1, 3 and 7, the set of three or more post-treatment days with the most plants imaged on every day (10 / 10 / 27); adding day 5 reduces this to 10 / 7 / 26, and any set including day 9 leaves no drought plant.

### 2.3 Leaf segmentation

Pear leaves were segmented automatically with SAM-3 (facebook/sam3; Carion et al. 2025), the concept-prompted successor of the Segment Anything Model (Kirillov et al. 2023†), applied to the 640/550/460 nm composite of each cube with the text prompt “leaf”, an instance-score threshold of 0.3 and a mask threshold of 0.5; when no instance passed the score threshold, the highest-scoring instance was kept. The largest instance was taken as the target leaf, and its mean spectrum was used. Cherry spectra are region-of-interest means drawn manually in ENVI for each target leaf. The whole workflow is summarized in Sect. 3.1 (Fig. 1).

**Fig. 1.**
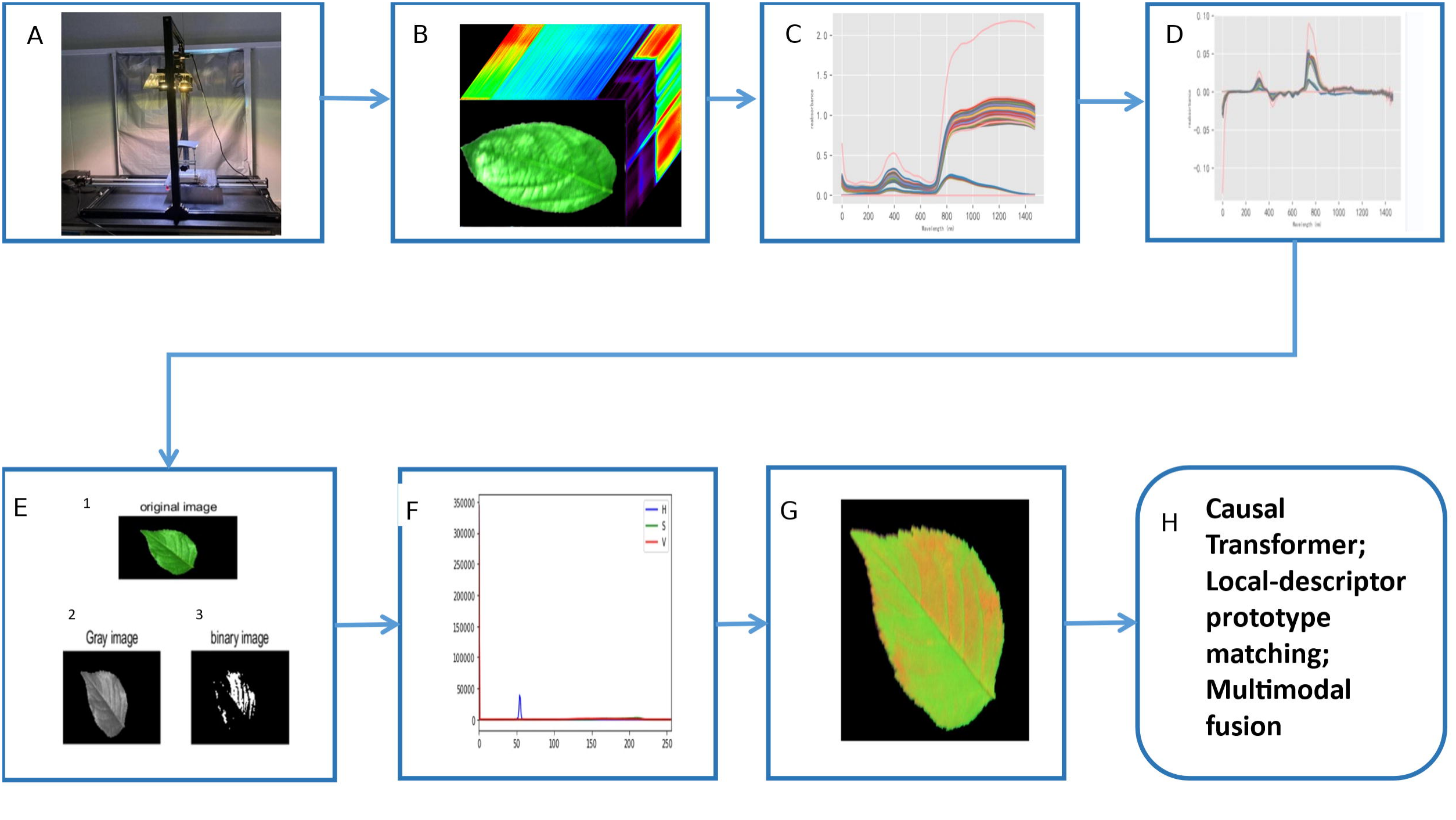
Workflow of this study. (A) Imaging rig. (B) Hyperspectral cube with its leaf region. (C) Raw spectra. (D) Spectra after preprocessing (Sect. 2.4). (E) Leaf image, grey-scale image and binary leaf mask. (F) HSV histograms of the leaf region. (G) HSV composite. (H) Model families evaluated. Examples are from cherry; for pear the leaf mask in (E) comes from SAM-3 (Sect. 2.3). *Alt text: Schematic flowchart showing eight panels (A–H) of the hyperspectral imaging and modelling pipeline, from the Resonon PIKA L imaging rig and leaf hyperspectral cube to preprocessing, HSV image feature extraction, and the evaluated sequence, single-date, and fusion models*.

### 2.4 Preprocessing

In pear, channels 381.4–389.48 nm were missing in every spectrum; cherry spectra had no missing values. For both species, analyses use the 280 channels from 400 to 1000 nm, which excludes the missing pear channels, and no sample was dropped for missing values. The steps were applied in this order. (1) Averaging, in raw reflectance: pear repeat shots of a leaf were averaged, then leaves of a plant were averaged to one plant-day spectrum; cherry has one ROI spectrum per plant-day. (2) Spectral normalisation per plant-day spectrum: single-date models used standard normal variate (SNV; Barnes et al. 1989) only; sequence and fusion models used Savitzky–Golay smoothing (window 11, order 2; Savitzky and Golay 1964) followed by SNV. (3) Per-channel z-scoring with mean and SD from the training plants only, for every model including PCA+XGBoost. Because SNV is non-linear, averaging before normalisation is not equivalent to normalising each leaf first. These are among the most common pre-processing steps for near-infrared spectra (Rinnan et al. 2009†).

The image descriptor is 64-dimensional: 16-bin histograms of H, S and V (48 values); mean and standard deviation of H, S, V, R, G and B within the leaf mask (12); the mean excess-green index; the fractions of yellow and brown leaf pixels; and the fraction of the image covered by the leaf mask. Each leaf image was resized to 128×128 for the descriptor. Like the spectra, the descriptor was averaged over repeat shots of a leaf and then over leaves of a plant-day. DN4 used one image per plant-day, the first leaf and first shot in sample-table order, resized to 64×64.

### 2.5 Causally supervised Transformer and sequence baselines

Each date’s spectrum is linearly embedded to 64 dimensions and added to a learned date-position code. A two-layer, four-head Transformer encoder (feed-forward width 256, GELU, dropout 0.1) processes the sequence under a causal mask, so that the output at position i depends on dates 1 to i only. The architecture follows the Transformer encoder (Vaswani et al. 2017) as used for satellite and spectral time series (Rußwurm & Körner 2020†; Hong et al. 2022†). A shared linear head at every position gives one prediction per prefix; supervising every position is a form of the auxiliary or deep supervision used to regularise deep networks (Caruana 1997†; Szegedy et al. 2015†). The multi-position loss is the cross-entropy averaged over all T positions (T = 6 for cherry, 3 for pear). We compared it with three final-position conditions: the same network supervised at the last position only; that loss multiplied by T; and final-position training for T times as many epochs. The loss-scaled condition does not equalise gradient magnitudes between conditions: under Adam, a constant loss factor is largely absorbed by the per-parameter normalisation and mainly changes the balance with weight decay. Models were trained with Adam (Kingma & Ba 2015; learning rate 10 ³, weight decay 10, 150 epochs, batch 32); each training curve was augmented with 8 Gaussian-jittered copies (σ = 0.05 in z units), generated inside the training fold. Channel z-scores were pooled over all dates of the training plants. The causal Transformer is trained on complete training sequences, so its accuracies at earlier positions describe the full-sequence model read out early; they are not a prospective evaluation in which only data up to that date exist.

As sequence baselines we trained a 64-unit GRU (Cho et al. 2014; a gated alternative to the LSTM of Hochreiter & Schmidhuber 1997†) separately for each prefix length and, for pear, a two-dimensional CNN over the date × wavelength matrix. For these per-prefix models the channel z-scores were fitted on dates 1 to t of the training plants only, so the prefix-t model uses no later date. Every network (here and below) was built after its seed was set, so a seed fixes the initial weights, augmentation noise and batch order regardless of what ran before.

### 2.6 Single-date classifiers

For each date separately, spectra were classified with PCA (10 components; Wold et al. 1987†) followed by XGBoost (200 trees, depth 3; Chen and Guestrin 2016). For pear, a one-dimensional CNN (three seeds) and a spectral Transformer and FT-style tabular network (one seed each) were also run before the algorithm set was reduced; they are reported in Supplementary Table S1 for reference only. Images were classified with DN4 (Li et al. 2019; Fig. 2, Sect. 3.1), a metric-based few-shot learner (Wang et al. 2021†): a four-block Conv-64F backbone with channel and spatial attention (Woo et al. 2018) yields 16 local descriptors per image; each query descriptor’s top-3 cosine similarities to a class’s pooled support descriptors are summed to give the class score. The network was trained from scratch for 400 steps of 3-way, 5-shot episodes (Sung et al. 2018), and each test fold was scored against 10 support sets drawn from the training fold.

**Fig. 2.**
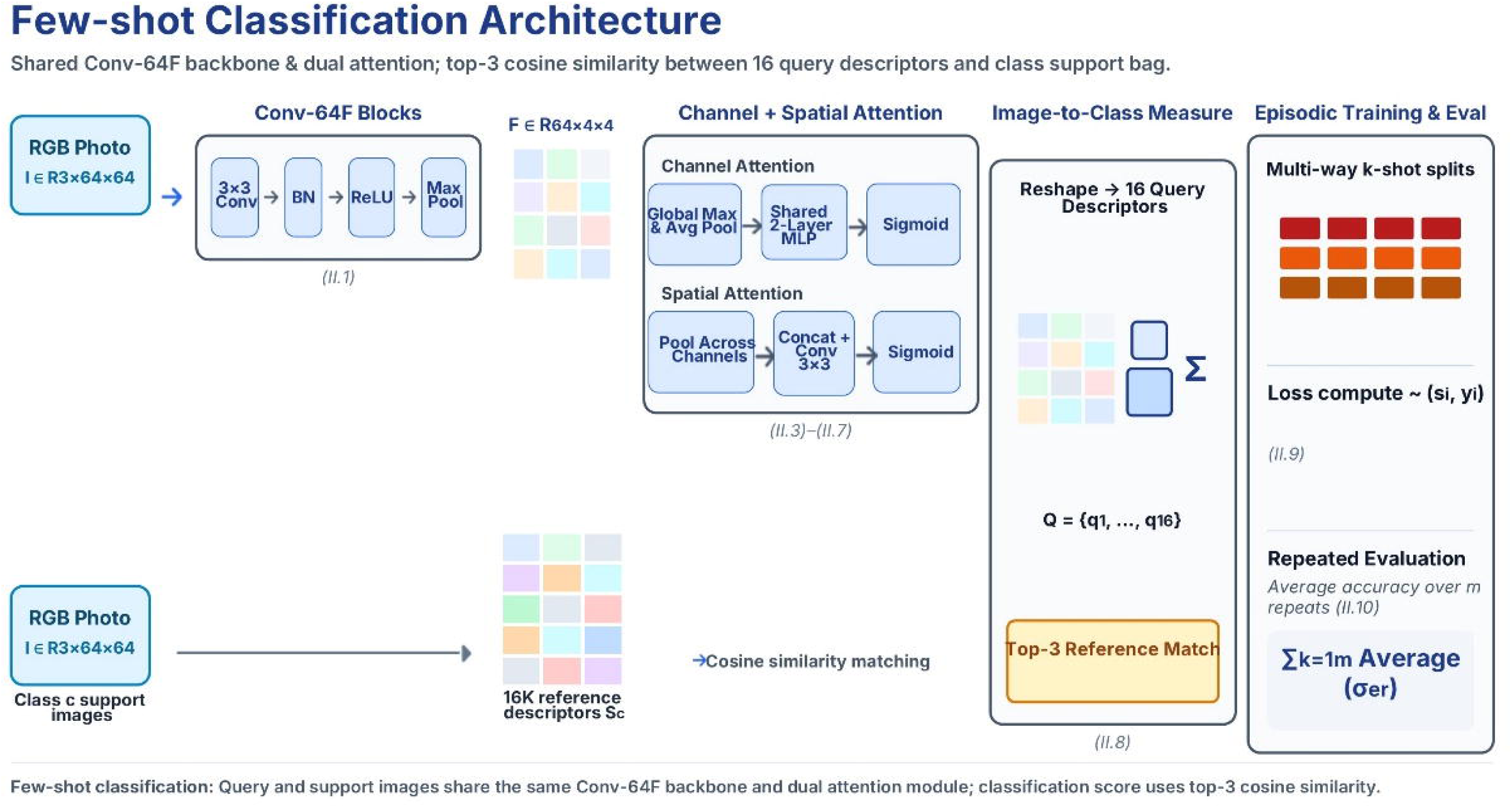
DN4 local-descriptor network used for the image modality (Sect. 2.6). Query and support images share a four-block Conv-64F backbone with channel and spatial attention; classification scores sum the top-3 cosine similarities between 16 query descriptors and the class support descriptors under episodic training and evaluation. *Alt text: Architecture diagram of the DN4 few-shot classification network, illustrating shared Conv-64F blocks, parallel channel and spatial attention modules, 16 reshaped query descriptors matched via top-3 cosine similarity to class support descriptors, and episodic training and evaluation*.

### 2.7 Multimodal fusion

Each modality was encoded by a 64-unit GRU over the date prefix, using plant-day spectra and plant-day HSV descriptors. Both branches were trained for 100 epochs on the inner-training plants of each outer training fold, with channel z-scores fitted on those plants and on dates 1 to t only; the stand-alone spectral GRU of Sect. 2.5 was trained for 150 epochs on all outer-training plants, so the two spectral results differ in training data and epochs. Instead of screening twelve fusion variants and reporting the best on the test data, we fixed three decision-level rules in advance (decision-level, or late, fusion; Kittler et al. 1998†; Baltrusaitis et al. 2019†), those that performed most consistently in the earlier analysis: (i) the unweighted mean of the two softmax outputs; (ii) a weighted mean with each branch weighted by its inner-validation accuracy; (iii) an adaptive rule that, when one branch’s inner-validation accuracy is below 1/3 + 0.02 (near three-class chance), uses the other branch alone for the whole outer fold, and otherwise weights each test plant’s two softmax outputs by their margins (top probability minus second). In every outer fold, the rule with the highest inner-validation accuracy (ties broken in the order listed) was applied to the outer test plants. Outer test plants were never used for training, parameter fitting or rule selection. The inner validation set held 20% of each class among the outer-training plants of the task (Sect. 2.8); in pear this was as few as one normal and one drought plant, so rule selection there rests on very few plants.

### 2.8 Evaluation protocol

For each species and each of three seeds (0, 1, 2) we generated, before any model was run, one assignment of plants to stratified five-fold splits grouped by plant, so that no plant contributes to both training and test data (Roberts et al. 2017†; Kapoor & Narayanan 2023†); every model and modality used these assignments, and a subset of plants (one date, or plants with complete sequences) inherits its plants’ folds. Different seeds therefore change both the split and the training randomness, and seed-to-seed SD reflects both. Inside each outer training fold, an inner validation set was drawn from the plants of the task itself, stratified by class (20% of each class, at least one plant when a class had two or more), with a fixed random state per seed and fold, so that all models run on the same plants share it; method choices made inside this inner split keep the outer test folds unbiased (Varma & Simon 2006†). Class counts for every task, seed, fold and role are given in the supplementary file fold_class_counts.csv; the inner validation set contained every class in every fold, whereas in the smaller pear subsets some outer test folds lacked a class. Results are therefore pooled out-of-fold predictions per seed, summarized as mean ± standard deviation over seeds. We report accuracy, macro-F1, balanced accuracy (Brodersen et al. 2010†), Cohen’s κ (Cohen 1960†) and per-class recall (Sokolova & Lapalme 2009†). Models are compared on the same plants, splits and seeds (Dietterich 1998†), and fusion is reported as the paired difference from the spectral branch per seed and window. Per-plant out-of-fold predictions are saved for every reported model.

The main analyses use post-treatment dates only: cherry days 2–12 for sequence and single-date models, and pear days 1, 3 and 7 for sequence models and days 1–9 for single-date models. Pre-treatment classification, baseline subtraction and the pear negative control are described in Supplementary Methods S1. Cherry SPAD was compared between groups on each of the 11 dates with all three groups by the Kruskal–Wallis test (Kruskal & Wallis 1952†), with ε² as effect size and Holm adjustment over dates (Holm, 1979).

### 2.9 Leaf area

To check whether the treatments changed leaf size, the projected area of the imaged leaf was measured as a pixel count, as in image-based leaf and shoot phenotyping (Bylesjö et al. 2008†; Fahlgren et al. 2015†). For pear, it is the number of pixels in the SAM-3 leaf mask of each hyperspectral cube (Sect. 2.3), averaged over the shots and leaves of a plant-day. For cherry, it is the number of leaf pixels in the visible image extracted from the cube, whose background had already been set to black: pixels with a maximum of R, G and B above 10, the largest 8-connected region, with holes filled (script cherry_leaf_area_extract.py, applied to the original 900 × 500 images; the 128 × 128 copies used for DN4 are too small for this). The script reproduced the pixel counts of all 507 images exactly, and the resulting leaf masks are deposited with the data. Cherry areas were available for 24 normal, 26 drought and 25 over-watered plants on days 0–12. Groups were compared on each date with the Kruskal–Wallis test, both on area and on area relative to the plant’s own day-0 area (normal and drought plants only in pear, because over-watered pear plants had no pre-treatment image), and pairs of groups with the Mann–Whitney U test (Mann & Whitney 1947†). No scale reference was imaged, so areas are given in pixels and not in cm²; they also depend on leaf posture and position under the camera, and each value describes the imaged leaf, not the whole plant. The leaf label recorded for a plant was not always the same on every date: in 46 of 173 post-treatment pear plant-days with a day-0 image, and in 3 of 432 cherry plant-days, the imaged leaf label differed from day 0 (in pear, labels are written either as a position from the top, such as top6, or as a number, so whether these are different leaves or different notations cannot be told from the labels). Relative area therefore compares the imaged leaf of a plant with that of its day-0 image and is not necessarily the growth of one leaf; as a sensitivity analysis, the relative-area tests were repeated on plant-days whose leaf label matched day 0.

Leaf outline shape was described on the same leaf masks by three dimensionless descriptors (script leaf_shape.py): circularity, 4π·area/perimeter², with the perimeter estimated from the weighted 3 × 3 boundary configuration; aspect ratio, the square root of the ratio of the two eigenvalues of the covariance of the leaf-pixel coordinates; and solidity, the leaf area divided by the area of its convex hull (similar size and shape parameters are used by leaf-image tools; Bylesjö et al. 2008†). On synthetic test shapes the perimeter estimator overestimates the perimeter of smooth outlines by about 5% (a disk gives circularity 0.905 instead of 1), so circularity values are lower than the geometric values and are used only to compare groups.

Cherry descriptors were computed from the original images with the same mask rule as the area (the masks reproduced all 507 areas); pear descriptors were computed from the SAM-3 leaf masks and assigned to the 434 plant-days of the area table by matching the mask area (422 plant-days matched one mask, 12 were the mean of two or three masks and took the mean descriptors). Two pear masks belonging to no plant-day of the area table, including one failed mask of 1,292 pixels, were not used; two pairs of pear masks have identical descriptors, which suggests that one image was filed twice, and were kept as in the area analysis. Groups were compared on each date by the Kruskal–Wallis test, on the descriptor and on its change from the plant’s day-0 value (normal versus drought by Mann–Whitney test in pear), with Holm adjustment over the post-treatment days of each descriptor. These descriptors describe the outline of the imaged leaf only; whole-plant structure, such as rosette area, height or branching, was not imaged.

### 2.10 Accuracy by day and band-wise separation

To show on which days each model separated the groups, balanced accuracy was computed for each post-treatment day from the out-of-fold predictions reported in Sect. 3.3–3.5; no model was retrained. Single-date models are scored on the plants imaged that day; sequence models (the causal Transformer at each sequence position, and the spectral and image GRU branches and nested fusion rule of the fusion pipeline) on the data up to that day. Accuracy is the mean over seeds. It was tested against chance by permuting the plant labels 2000 times, applying each permutation to every seed and averaging, with a one-sided p-value computed so that it cannot be zero (Phipson & Smyth 2010†); p-values were Holm-adjusted over each model’s post-treatment days, and the earliest day of a model is the first day with an adjusted p < 0.05. For each day and each of the 280 bands, the Kruskal–Wallis ε² across the three groups was computed on the SNV spectra. This is a univariate measure of how far the groups differ at each band; it is not the feature importance of any of the models.

#### Statistical Analysis

Exact sample sizes (n) for each experimental group, imaging date, and model subset are detailed in Table 1 and Supplementary Table S2. Repeat shots of the same leaf and multiple leaves of the same plant were averaged to one plant-day value so that biological replicates (distinct plants) were never treated as independent technical replicates. Model comparisons and multimodal fusion evaluations used a paired design across identical plant-grouped stratified five-fold splits and three random seeds (0, 1, 2). Cherry SPAD readings, projected leaf area, and leaf-shape descriptors were compared between groups on each date using the non-parametric Kruskal–Wallis test (with ε² as effect size), followed by pairwise Mann–Whitney U tests where applicable. Permutation tests (2,000 permutations for accuracy-by-day tests; 200 permutations for pear matched negative controls) were used to evaluate classification performance against chance (one-sided) and paired swap differences (two-sided). Multiple comparisons across dates were corrected using the Holm–Bonferroni procedure. All statistical analyses and modelling were performed in Python [specify exact version, e.g. 3.10, and package versions such as scikit-learn, SciPy, PyTorch, XGBoost before final submission].

## Results

### 3.1 Overview of the workflow in this study

### 3.2 Leaf chlorophyll (SPAD) differed little between water treatments

Cherry group means of SPAD differed by at most 2.3 units on any date (Fig. 3A; Supplementary Table S3). The Kruskal–Wallis test gave p < 0.05 on 1 of 11 dates (smallest p = 0.028, on 22 October) and on none after Holm adjustment; ε² was at most 0.059. The over-watered group had the highest mean from 20 October to 1 November, including the pre-treatment date. A non-significant test does not show that the groups had equal chlorophyll; with 30 plants per group these data can exclude only large differences. In pear group means, the over-watered group was lowest from the first date (24 July) and the normal group highest from 29 July (Fig. 3B); because only group means were available, no test was possible.

**Fig. 3.**
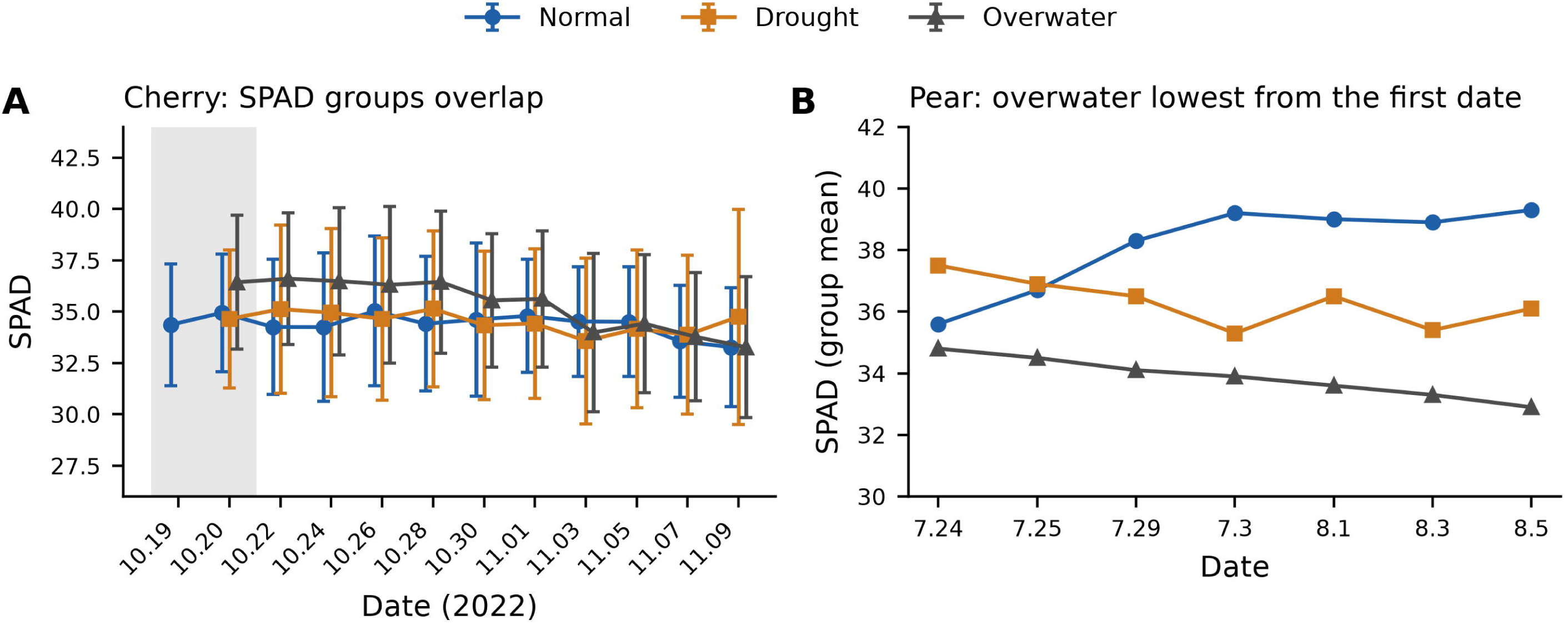
Leaf chlorophyll (SPAD) by date and treatment. (A) Cherry, mean ± SD over 29–30 plants per group and date (biological replicates); grey band indicates dates up to the pre-treatment date. (B) Pear, group means as tabulated (no per-plant values available). *Alt text: Two-panel line plot comparing leaf SPAD chlorophyll readings across dates for normal, drought, and over-watered seedlings. In cherry (A), all three groups overlap closely throughout; in pear (B), the over-watered group mean is lowest from the first date*.

### 3.3 Multi-position supervision improved accuracy in cherry but not in pear

Multi-position supervision gave higher full-sequence accuracy than final-position supervision in cherry and lower accuracy in pear (Table 2; Fig. 4C, d). On the full cherry sequence (days 2– 12), the causal Transformer reached 88.1 ± 2.2% with multi-position supervision against 81.9 ± 2.2% with final-position supervision, 83.3 ± 0.8% with the loss scaled by T and 83.8 ± 4.6% with T times the epochs; the paired differences were +6.2, +4.8 and +4.3 points, positive for every seed. This ordering is specific to the six post-treatment dates: when the same network was trained on seven positions with the pre-treatment date first, multi-position supervision reached 79.0 ± 7.3% and final-position supervision 84.3 ± 4.3% (Supplementary Results S2). Cherry over-water recall was 80.6 ± 4.8% with multi-position and 73.6 ± 2.4% with final-position supervision. On pear, multi-position supervision reached 85.1 ± 9.3% against 94.3–95.7% for the three final-position conditions (paired differences −10.6, −10.6 and −9.2 points, negative for every seed). The earlier report of 77.6% versus 60.6% on cherry is thus matched in direction but not in size; because the earlier training code and run records were not available, we cannot say which difference between the protocols accounts for the gap.

**Fig. 4.**
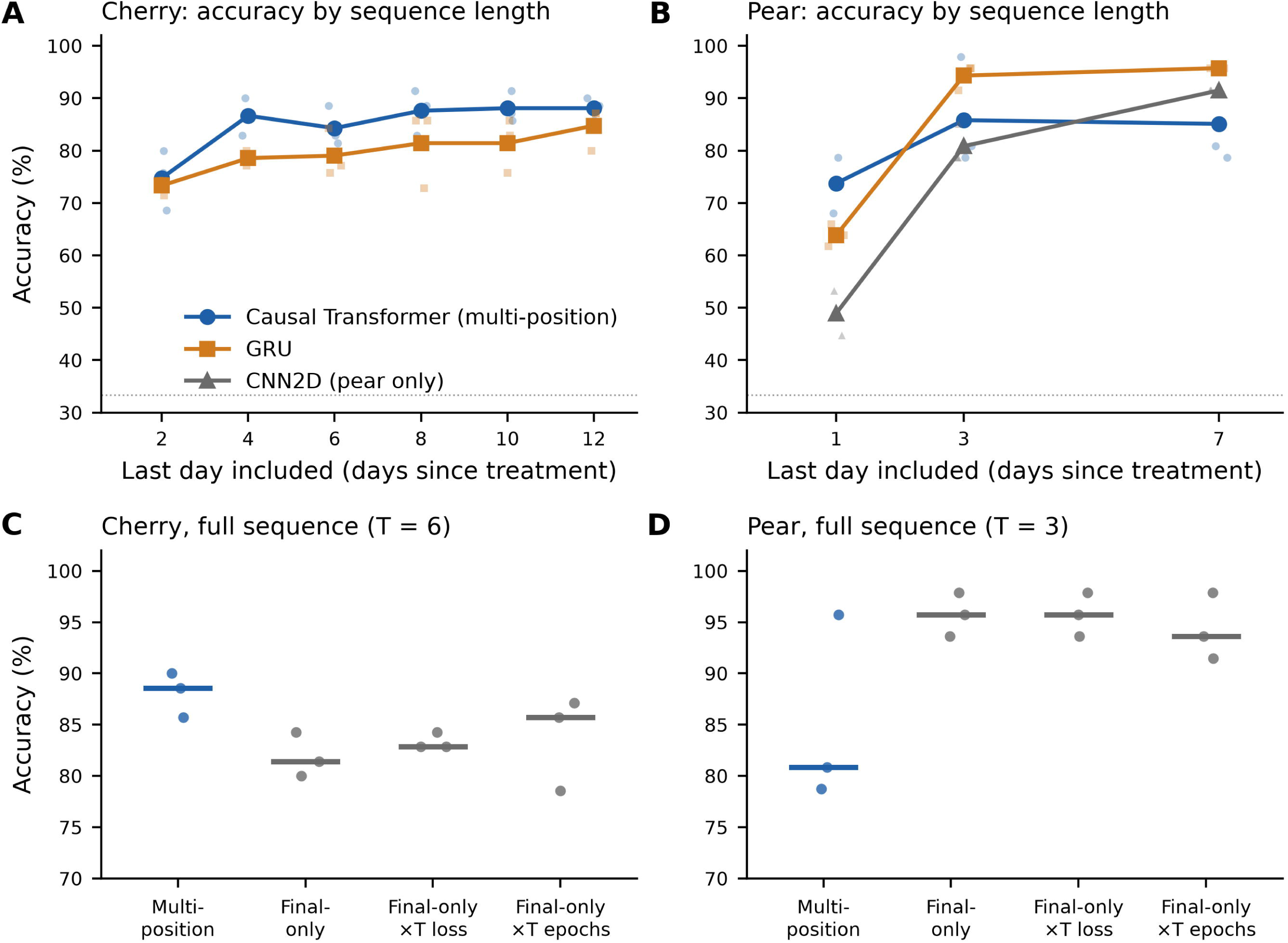
Hyperspectral sequence models. (A, B) Accuracy against the last date included, for the multi-position causal Transformer (one model, read out at each position), a GRU trained per prefix and (pear) a CNN2D trained per prefix; points represent three random seeds and lines represent means. (C, D) The four supervision conditions on the full sequence; points are seeds and horizontal bars are medians. Cherry n = 70, pear n = 47; plant-grouped five-fold splits; three seeds. *Alt text: Four-panel plot comparing hyperspectral sequence models. Top panels show accuracy rising with sequence length in cherry (A) and pear (B). Bottom panels show full-sequence accuracy across four supervision conditions, with multi-position supervision highest in cherry (C) and lowest in pear (D)*.

**Table 2.** Causal Transformer accuracy on the full sequence (cherry days 2–12, n = 70; pear days 1, 3, 7, n = 47). Mean ± SD over three seeds; ×T indicates a factor equal to the number of dates (6 for cherry, 3 for pear).

| **Supervision** | **Cherry accuracy** | **Cherry balanced acc.** | **Cherry over-water recall** | **Pear accuracy** | **Pear balanced acc.** | **Pear over-water recall** |
|---|---|---|---|---|---|---|
| All positions (multi-position) | 88.1 ± 2.2% | 88.2 ± 2.1% | 80.6 ± 4.8% | 85.1 ± 9.3% | 83.7 ± 8.5% | 87.7 ± 10.7% |
| Final position | 81.9 ± 2.2% | 82.0 ± 2.2% | 73.6 ± 2.4% | 95.7 ± 2.1% | 93.3 ± 3.3% | 100.0 ± 0.0% |
| Final position, loss × T | 83.3 ± 0.8% | 83.5 ± 0.8% | 75.0 ± 4.2% | 95.7 ± 2.1% | 93.3 ± 3.3% | 100.0 ± 0.0% |
| Final position, epochs × T | 83.8 ± 4.6% | 84.0 ± 4.6% | 72.2 ± 4.8% | 94.3 ± 3.3% | 91.8 ± 4.3% | 98.8 ± 2.1% |

Accuracy rose as later dates were added (Fig. 4A, b). In cherry, the multi-position Transformer reached 74.8% from day 2 alone and 88.1% with all six dates; the per-prefix GRU reached 73.3% from day 2 alone and rose to 84.8% at day 12. In pear, accuracy from day 1 alone was 73.8% for the Transformer and 63.8% for the GRU; with all three dates the GRU reached 95.7 ± 0.0% and the CNN2D 91.5 ± 0.0%. Because the Transformer’s early positions come from a model trained on complete sequences (Sect. 2.5), these curves show how accuracy depends on the dates available to the classifier, not how early stress could be detected prospectively.

### 3.4 Spectra separated the groups on single dates much more consistently than spectrally derived images

On post-treatment dates, PCA+XGBoost on spectra reached 67.6–76.1% balanced accuracy in cherry (days 2–12) and 60.1–84.4% in pear (days 1–9; chance 33.3%), best on day 8 in cherry and day 7 in pear (Fig. 5; Supplementary Table S1). In pear, accuracy did not increase steadily with time. Groups were already separable on the pre-treatment dates (Supplementary Results S2), so these accuracies cannot be read as a measure of the water-stress effect alone; Sect.

**Fig. 5.**
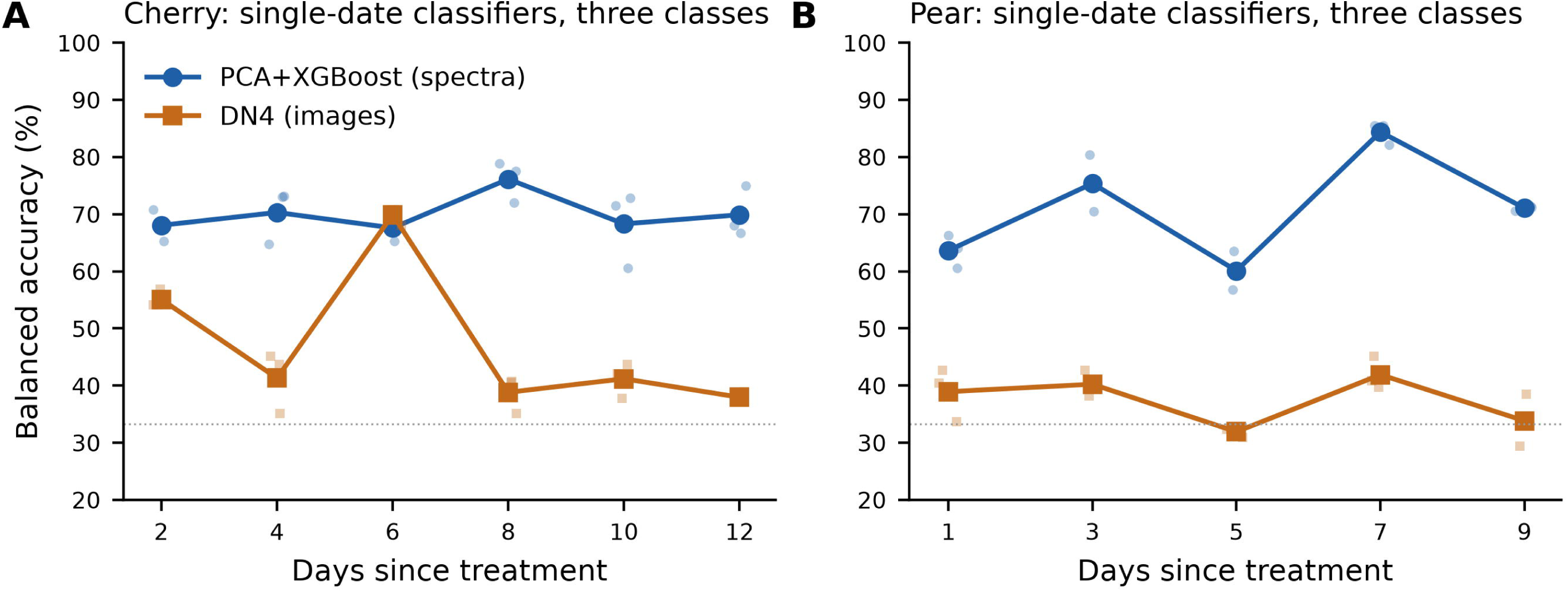
Balanced accuracy of single-date classifiers on post-treatment dates: PCA+XGBoost on spectra and DN4 on spectrally derived visible images, three classes (chance 33.3%, dotted line). Points represent three random seeds and lines represent means. Biological replicates per date: cherry 71–74 plants; pear 46–89 plants. *Alt text: Two-panel line plot comparing single-date balanced accuracy for spectral PCA+XGBoost and image-based DN4 across post-treatment days. Spectral PCA+XGBoost consistently achieves 60–84% in both species, whereas DN4 remains near the 33.3% chance line on most dates*.

### 4.2 discusses this.

DN4 on spectrally derived visible images was near chance on most dates: 38.0–69.9% balanced accuracy on the cherry post-treatment dates (best day 6, 69.9%) and 31.9–41.9% on the pear post-treatment dates. The isolated cherry peak, flanked by near-chance dates, could reflect a date-specific acquisition difference or a transient leaf symptom; these data do not distinguish the two.

### 3.5 Fusion with images did not consistently improve on spectra alone

Fusion did not improve on the spectral branch consistently (Fig. 6; Table 3). Averaged over seeds, the paired difference between the nested-selected fusion and the spectral GRU branch ranged from −2.9 to +1.0 points across the 6 cherry windows; in no window was fusion at least as accurate as the spectral branch for all three seeds. In pear the difference ranged from −7.8 to −3.5 points. The image GRU alone reached 56.7–69.5% in cherry and 39.0–52.5% in pear. Had the best of the three rules been picked on the outer test folds instead, the difference from the spectral branch would have been +0.5 to +1.4 points in cherry and −0.7 to +0.7 in pear; this shows the optimism that selecting on test data adds.

**Fig. 6.**
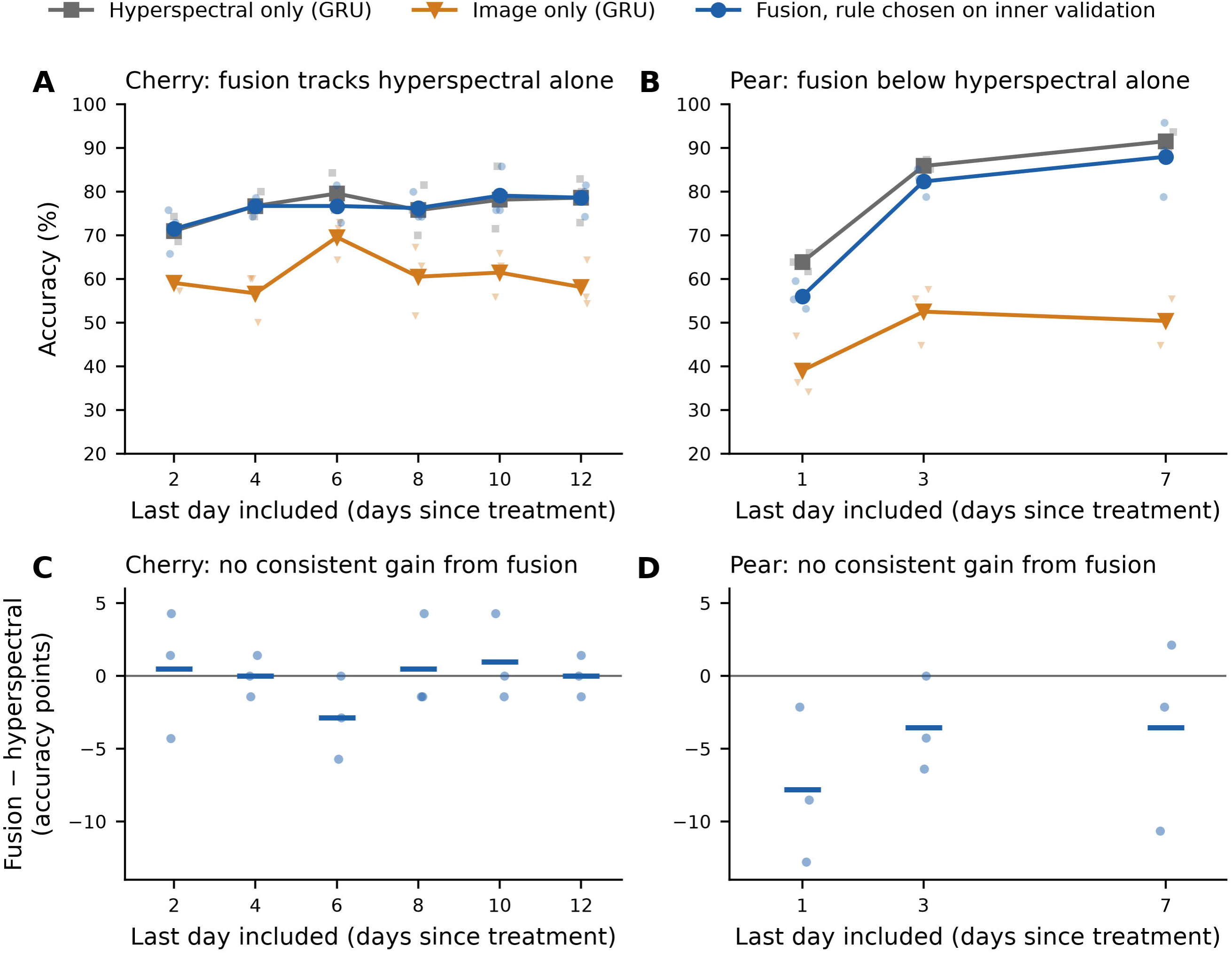
Fusion versus single modalities. (A, B) Accuracy against the last date included for the spectral GRU branch, the image GRU branch and fusion with the rule chosen on inner validation. (C, D) Paired difference (fusion minus spectral GRU branch) per seed (points) and mean (horizontal bars). Three seeds; plant-grouped five-fold splits. *Alt text: Four-panel plot comparing multimodal fusion against single-modality GRU branches. Top panels show fusion tracking the spectral branch in cherry (A) and falling below it in pear (B). Bottom panels show paired accuracy differences hovering around zero in cherry (C) and negative in every pear window (D)*.

**Table 3.** Full-sequence accuracy of multimodal fusion branches and decision rules (mean ± SD over three seeds). The nested-selected rule is the reported fusion result; individual rules are shown for reference.

| **Model** | **Cherry (days 2–12)** | **Pear (days 1, 3, 7)** |
|---|---|---|
| Spectral GRU branch | 78.6 ± 5.2% | 91.5 ± 2.1% |
| Image GRU branch | 58.1 ± 5.4% | 50.4 ± 5.4% |
| 50/50 average | 78.1 ± 3.0% | 85.1 ± 5.6% |
| Accuracy-weighted average | 77.6 ± 4.1% | 92.2 ± 3.3% |
| Adaptive rule | 76.7 ± 3.0% | 88.7 ± 4.4% |
| Rule chosen on inner validation | 78.6 ± 3.8% | 87.9 ± 8.6% |

### 3.6 Projected leaf area and leaf shape changed little under the treatments

Projected leaf area separated the treatment groups little in either species (Supplementary Results S3; Supplementary Figures S3 and S4; Supplementary Table S6). In pear, normal and drought plants did not differ before treatment (Kruskal–Wallis p = 0.926 on day −4 and p = 0.802 on day 0). Relative to the plant’s day-0 image, the median relative area of drought plants was larger than that of normal plants on day 1 (1.12 versus 1.00; Mann–Whitney p < 0.001), but not on days 3–9 (p = 0.20–0.91); restricted to plant-days with the day-0 leaf label, the day-1 difference remained (1.12 versus 1.00, p < 0.001), days 3, 7 and 9 again showed none (p = 0.06–0.72), and day 5 kept only 2 drought plants. In cherry, area did not differ between groups on day 0 (p = 0.106). Relative to day 0, drought plants had a slightly larger relative area than normal plants on days 6, 8 and 12 (median ratio 1.020, 1.066 and 1.074 versus 0.990, 1.027 and 1.033; Mann–Whitney p = 0.0040, < 0.001 and 0.0027), but not on days 2, 4 and 10. The 3 cherry plant-days with another leaf label did not change these results (Supplementary Results S3). No consistent drought-related decrease in projected leaf area was observed in either species. This is not the same as no decrease: in cherry, the median relative area of normal plants was 0.990 on day 6, 16 of 24 normal plants on day 6 and 9 of 24 drought plants on day 4 were below their day-0 area.

Leaf outline shape also differed little (Supplementary Results S5; Supplementary Figure S8; Supplementary Table S7). After Holm adjustment, the only differences were in cherry on day 6, where drought leaves had a higher median circularity (0.604, against 0.577 normal and 0.583 over-watered; adjusted p = 0.0030) and solidity (adjusted p = 0.026); the change in circularity from day 0 also differed on that day (adjusted p = 0.0098). Pear showed no difference in any descriptor on any day. A one-day difference that does not recur on days 8–12 is not evidence of a drought-related change in leaf form.

### 3.7 Most spectral models separated the groups from the first post-treatment date

Supplementary Figures S5 and S6 give the balanced accuracy of every model on every post-treatment day (Supplementary Results S4). In cherry, every model, DN4 included, was above chance on day 2, the first post-treatment date. The multi-position Transformer rose from 74.9% on day 2 to 88.2% on day 12, while single-date PCA+XGBoost stayed between 67.6% and 76.1%. In pear, all spectral models and the nested fusion rule were above chance on day 1 except the final-position Transformer, which was above chance from day 3, as was the image GRU; DN4 was above chance on no day. Because the groups were already separable before treatment (cherry PCA+XGBoost 66.4% on day 0; Supplementary Results S2), the earliest significant day coincides with the first imaged post-treatment date and cannot be read as the time at which water stress became detectable. Band-wise separation (Supplementary Figure S7) changed from day to day: in cherry, the largest ε² lay between 691 and 825 nm on every day and was highest on days 2 and 8 (0.55 and 0.61); in pear, 94–100% of the bands with ε² > 0.3 on days 3–9 lay above 740 nm, although the single largest value on day 5 was at 516 nm.

## Discussion

### 4.1 Multi-position supervision

With identical splits, seeds and controls, averaging the loss over every date prefix raised full-sequence accuracy in cherry, by +4.3 to +6.2 points over the final-position conditions with every seed in favour, but lowered it in pear, where it was below every final-position condition. Three seeds and 70 cherry plants give a rough estimate, and the cherry result was sensitive to the dates used: in a run with the same code, plants, splits and seeds that also included the pre-treatment date as the first of seven positions, multi-position supervision reached 79.0 ± 7.3% against 84.3 ± 4.3% for final-position supervision (Supplementary Results S2). One possible explanation for the pear result is that the multi-position loss spends most of its weight on short prefixes: with three pear dates, two of the three loss terms concern windows that lack the latest date, and pear accuracy from day 1 alone was low. With six cherry dates, accuracy from intermediate prefixes was already close to the full-sequence value (Fig. 4A), so supervising them might act as a regulariser; these data do not test this. These data therefore show no general advantage of either scheme. The earlier cherry gap (77.6% versus 60.6%) was matched in direction but not in size; since sample set, preprocessing, splits and training code all differ from the earlier analysis and its run records were not available, the size of the earlier result should be regarded as unconfirmed rather than explained.

Supervising every prefix resembles the auxiliary classifiers used to regularise deep convolutional networks (Szegedy et al. 2015†) and multi-task learning, in which related targets share one representation (Caruana 1997†). In crop-type mapping from satellite time series, attention-based models classified whole seasons well (Rußwurm & Körner 2020†; Sainte Fare Garnot et al. 2020†), and an objective that rewards early correct decisions traded some full-season accuracy for earlier labels (Rußwurm et al. 2023†); temporal deep models of plant phenotypes also gained from using several dates rather than one (Taghavi Namin et al. 2018†). Our results agree with these studies in that accuracy rose as dates were added (Fig. 4A, b), but they show that the extra supervision of short prefixes can help or hurt depending on how informative those prefixes are: in pear, where the first date alone carried little information, it lowered full-sequence accuracy. In HSI studies of drought, time-courses of cereals, maize and lettuce have been analysed (Römer et al. 2012†; Mertens et al. 2021†; Kandpal et al. 2026†), but we know of no earlier comparison of supervision schemes for sequence models of plant spectra.

### 4.2 Baseline differences and acquisition date

Restricting the main analyses to post-treatment dates does not remove two limitations of the design. First, spectra separated the treatment groups before the treatments began (Supplementary Results S2): cherry PCA+XGBoost reached 66.4% balanced accuracy on day 0, and pear normal and drought plants were separated with 68.7% and 77.8% on days −4 and 0. Group allocation, plant history or acquisition order can produce such differences, so a high post-treatment accuracy does not by itself demonstrate a water-stress signal; these data cannot show how much of it comes from pre-existing differences, nor that stress effects were absent. Second, in pear the over-watered plants were imaged at equal days since treatment but on other calendar dates than the normal and drought plants, and on the two shared dates they were at a different treatment stage (Sect. 2.1). Subtracting each plant’s own pre-treatment spectrum raised cherry accuracy from day 6 onward, while in pear the change between the two pre-treatment dates already predicted normal versus drought, and in a paired swap test the post-treatment change was not unusually different from this control on any day, which does not show the two are equally predictive (Supplementary Results S2); neither result resolves the question. Separate analyses of this material, not part of the present pipeline, also found that background reference spectra (white board, black card) differed between groups on the same day; we report this as a pointer to a possible acquisition effect, not as a tested result. Cherry SPAD differences between groups were small on every date, and the over-watered cherry group already had the highest mean before treatment. Separating treatment from these effects would require randomised imaging order, same-day imaging of all groups, or held-out acquisition sessions. Projected leaf area offers a limited check on what the spectra may respond to: it showed no consistent drought-related decrease in either species (Sect. 3.6). Because it is an uncalibrated pixel count of the imaged leaf, which also depends on leaf posture and position and was not always taken on the same leaf, it can neither exclude wilting nor show that the spectral separation is independent of leaf size. Over-watered pear plants had smaller projected areas on days 1–5, but with no pre-treatment image of these plants this cannot be told apart from a difference present before treatment. The same applies to the accuracy timelines (Sect. 3.7): that most models were above chance on the first post-treatment date shows that the groups were separable then, not that stress was detected early.

These limitations bear on how our accuracies compare with earlier HSI studies of water stress. Reported results are often high: a CNN on optimised indices classified six stress levels with 83.4% accuracy (Poornima & Edward 2025), regression models of drought-related traits in tea reached test R² of about 0.76–0.90 (Li et al. 2025a), leaf water potential of poplar was predicted with R² of about 0.78 (Gong et al. 2026), a vineyard study classified three grapevine water-status classes with 74% accuracy from SWIR images (Laroche-Pinel et al. 2024), and combined reflectance and fluorescence imaging separated drought-treated lettuce within days (Kandpal et al. 2026†). Our post-treatment balanced accuracies for single-date spectra (67.6–76.1% in cherry, 60.1–84.4% in pear) are of a similar order, yet our controls show a comparable separation before treatment. The studies above that we could read in full evaluated models on random splits of samples, and their designs included no classification control before treatment (Li et al. 2025a; Gong et al. 2026; Poornima & Edward 2025); where samples of one plant enter both training and test sets, plant-level differences of this kind raise test accuracy (Kaufman et al. 2012†; Roberts et al. 2017†; Kapoor & Narayanan 2023†), as spatially structured validation has shown for ecological maps (Ploton et al. 2020†). We therefore suggest that a pre-treatment classification control and plant-grouped splits be reported alongside accuracy in such studies.

The wavelengths that separated our groups agree with known reflectance responses to stress. In cherry, the largest ε² lay between 691 and 825 nm, around the red edge, whose position shifts with chlorophyll content and which is among the most consistent reflectance responses to stress (Carter 1993†; Gitelson et al. 2003†); in pear, most strongly separating bands lay above 740 nm, in the near-infrared plateau that depends on leaf internal structure and, towards 970 nm, on leaf water (Jacquemoud & Baret 1990†; Penuelas et al. 1997†; Ceccato et al. 2001†). In Rhamnus leptophylla, reflectance at 540–560 nm and 750–1100 nm likewise distinguished drought levels (Li et al. 2025b). Because our groups already differed before treatment, these bands show where the groups differed, not necessarily where water stress acted.

The physiological measurements also differ from what earlier studies would lead one to expect. Waterlogging lowers chlorophyll content and photosynthesis of fruit crops (Topali et al. 2024) and damaged sweet-cherry rootstocks in pot experiments (Wang et al. 2023), whereas our over-watered cherry plants had the highest SPAD before and after treatment. Our cherry over-watering replenished the substrate to saturation daily rather than keeping the root zone submerged, and SPAD is an indirect, non-linear measure of chlorophyll (Uddling et al. 2007†; Ling et al. 2011†), so the treatment may have been milder or the measure insensitive; these data do not distinguish the two. Likewise, image-based studies of whole shoots found smaller projected area under water deficit (Fahlgren et al. 2015†; Neilson et al. 2015†; Ge et al. 2016†), consistent with the sensitivity of leaf expansion to water deficit (Tardieu et al. 2011†), and drought can change leaf rolling and form (Kadioglu et al. 2012†; Chitwood & Sinha 2016†). We measured one target leaf that had largely expanded before treatment, over 9–12 days and at uncalibrated scale, which may explain why neither its projected area nor its outline changed consistently.

### 4.3 Fusion

Once the fusion rule was chosen on inner validation, fusion did not reliably gain accuracy over the spectral branch in cherry and lost accuracy in every pear window. The image branch was weak, and the visible images were derived from the same cubes as the spectra, so they could add little independent information. In pear the inner validation sets contained as few as one normal and one drought plant, which makes rule selection unstable. Selecting the best rule on test folds would have added apparent gains; nested selection or a single pre-registered rule should be standard when several fusion variants are screened on small cohorts, as shown for model selection by cross-validation in general (Varma & Simon 2006†).

Decision-level combination gains most when the combined classifiers make independent errors (Kittler et al. 1998†), and multimodal learning in general gains when the modalities carry complementary information (Ramachandram & Taylor 2017†; Baltrusaitis et al. 2019†).

Combinations of HSI with sensors that measure a different property, such as thermal imaging of stomatal closure (Gerhards et al. 2019†) or chlorophyll fluorescence (Kandpal et al. 2026†), have been used for stress assessment; an image rendered from three bands of the same cube offers no such independent property, which is consistent with the absence of a gain here.

### 4.4 Image modality

Neither species had photographs from an independent camera in the data analysed here. For pear, images were composites of three hyperspectral bands masked by SAM-3; for cherry, they were extracted directly from the cubes. DN4 was near chance on most dates, and its few above-chance dates were isolated rather than progressive. Conclusions about colour imagery, including the earlier comparison with DINOv2-based models, should not be drawn from these data. Few-shot learners have classified plant diseases from few images when the symptoms are visible (Argüeso et al. 2020†; Li & Chao 2021†); in our seedlings the treatments produced no consistent visible change in leaf area or shape (Sect. 3.6), which may explain why DN4 stayed near chance. RGB-based studies of drought have mostly measured shoot size and colour over weeks (Fahlgren et al. 2015†; Neilson et al. 2015†), a longer and larger-scale signal than one leaf over 9–12 days.

### 4.5 Limitations

Treatment labels are partly confounded with pre-existing differences and, for pear over-watering, with calendar date and treatment stage (Sect. 2.1, 4.2); the size of these effects cannot be estimated from the present design.

Cherry spectra and images are paired at plant-and-date level, because ROI spectra do not identify the leaf; DN4 uses one image per plant-day while spectra and HSV descriptors average all leaves.

Pear sequence models use 47 plants with an unbalanced class distribution (10 normal, 10 drought, 27 over-water) and only three common dates; inner validation sets hold as few as one plant of some classes, and some outer test folds of small pear subsets lack a class.

Three seeds give a rough estimate of variation; because each seed also changes the split, seed SD mixes split and training variation, and pooled out-of-fold accuracy over 17–89 plants has a sampling uncertainty of several points.

The supplementary baseline subtraction was possible only for cherry (all groups) and for pear normal and drought plants; cherry lacks a second pre-treatment date for a negative control, and the pear matched controls rest on 17–58 plants.

The causal Transformer is trained on complete training sequences; its early-position accuracies are not a prospective early-detection evaluation.

Pear SPAD was available only as group means. Leaf area was measured as uncalibrated projected pixels of the imaged leaf, whose label changed between dates for some plants (mostly pear), not as whole-plant (rosette) area, and cherry areas were available for 75 of the 90 plants.

Leaf-shape descriptors describe the outline of one imaged leaf per plant-day at uncalibrated scale, and the perimeter estimator lowers the circularity of smooth outlines; whole-plant structure was not imaged. The band-wise ε² maps are univariate and do not show which bands the classifiers used.

Of the twelve fusion variants and the DINOv2-based image models of the earlier version, only three fusion rules were re-run; the others were not re-evaluated under the new protocol.

## Conclusion

Re-evaluated on post-treatment data with one sample table, plant-grouped splits fixed before modelling, three seeds and nested fusion selection, the cherry and pear data do not support a general advantage of multi-position supervision: it was higher in cherry on the six post-treatment dates but lower when the pre-treatment date was added, and lower in pear, and do not reproduce the earlier findings that local-descriptor image classification is effective or that fusion generally improves on the better modality. Spectral classifiers reach high post-treatment accuracy, but the supplementary pre-treatment controls show that groups were already separable before treatment, and pear over-watering is confounded with calendar date and treatment stage, so that accuracy cannot be taken as a direct measure of water stress. For small multi-date phenotyping studies, we recommend recording baselines for every plant on at least two dates, imaging groups in randomized order on the same days, fixing splits across all models, selecting methods only on inner validation, and reporting paired, multi-seed comparisons with matched negative controls before attributing accuracy to water stress or to architecture.

## Abbreviations

CNN: convolutional neural network;
DN4: Deep Nearest Neighbor Neural Network;
GRU: gated recurrent unit; HSI, hyperspectral imaging;
OOF: out-of-fold;
PCA: principal component analysis;
ROI: region of interest;
SAM-3: Segment Anything Model 3;
SG: Savitzky–Golay;
SNV: standard normal variate;
SPAD: soil-plant analysis development chlorophyll meter reading.

## Supplementary data

The following supplementary data are available at JXB online.

**Methods S1.** Pre-treatment classification, baseline subtraction, and pear matched negative control procedures.

**Results S2.** Pre-treatment classification, baseline subtraction, and matched negative control outcomes for cherry and pear.

**Results S3.** Detailed statistical tests for projected leaf area in pear and cherry.

**Results S4.** Accuracy by post-treatment day and univariate band-wise separation (ε²) across wavelengths.

**Results S5.** Leaf outline shape descriptors (circularity, aspect ratio, and solidity) across dates.

**Table S1.** Performance summary of every algorithm run across spectral sequence, single-date, image, and fusion models.

**Table S2.** Number of plants per imaging date and treatment group computed from the auditable sample table.

**Table S3.** Cherry SPAD chlorophyll meter readings by date, including group means, Kruskal–Wallis statistics, and Holm-adjusted p-values.

**Table S4.** Single-date PCA+XGBoost balanced accuracy on raw versus baseline-subtracted spectra across three seeds.

**Table S5.** Pear matched negative control comparing pre-treatment change (day 0 − day −4) and post-treatment change (day d − day 0) with permutation p-values.

**Table S6.** Leaf area Kruskal–Wallis and Mann–Whitney U test results by day since treatment for pear and cherry.

**Table S7.** Leaf-shape descriptor medians and Holm-adjusted Kruskal–Wallis test results by day since treatment.

**Fig. S1.**
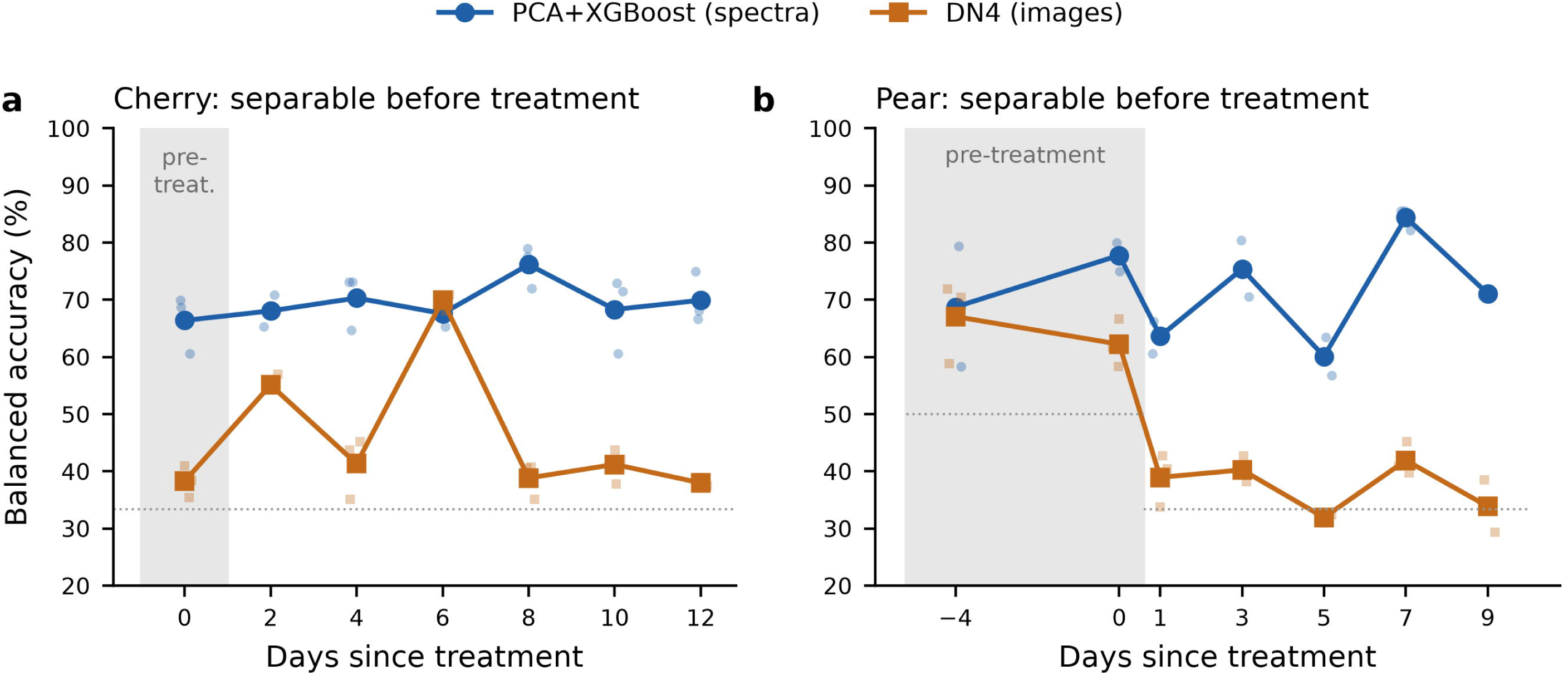
Balanced accuracy of single-date classifiers including pre-treatment dates for cherry and pear.

**Fig. S2.**
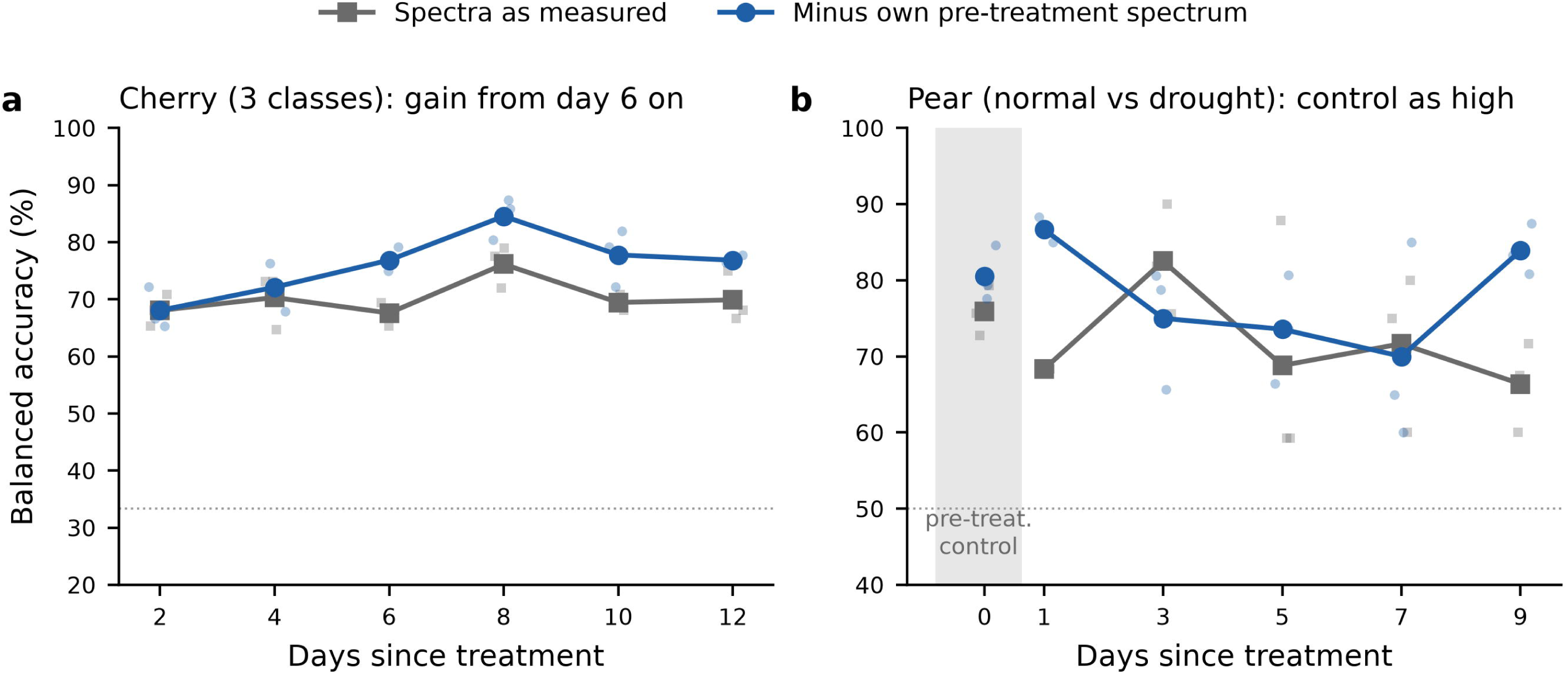
Single-date PCA+XGBoost balanced accuracy on raw versus baseline-subtracted spectra.

**Fig. S3.**
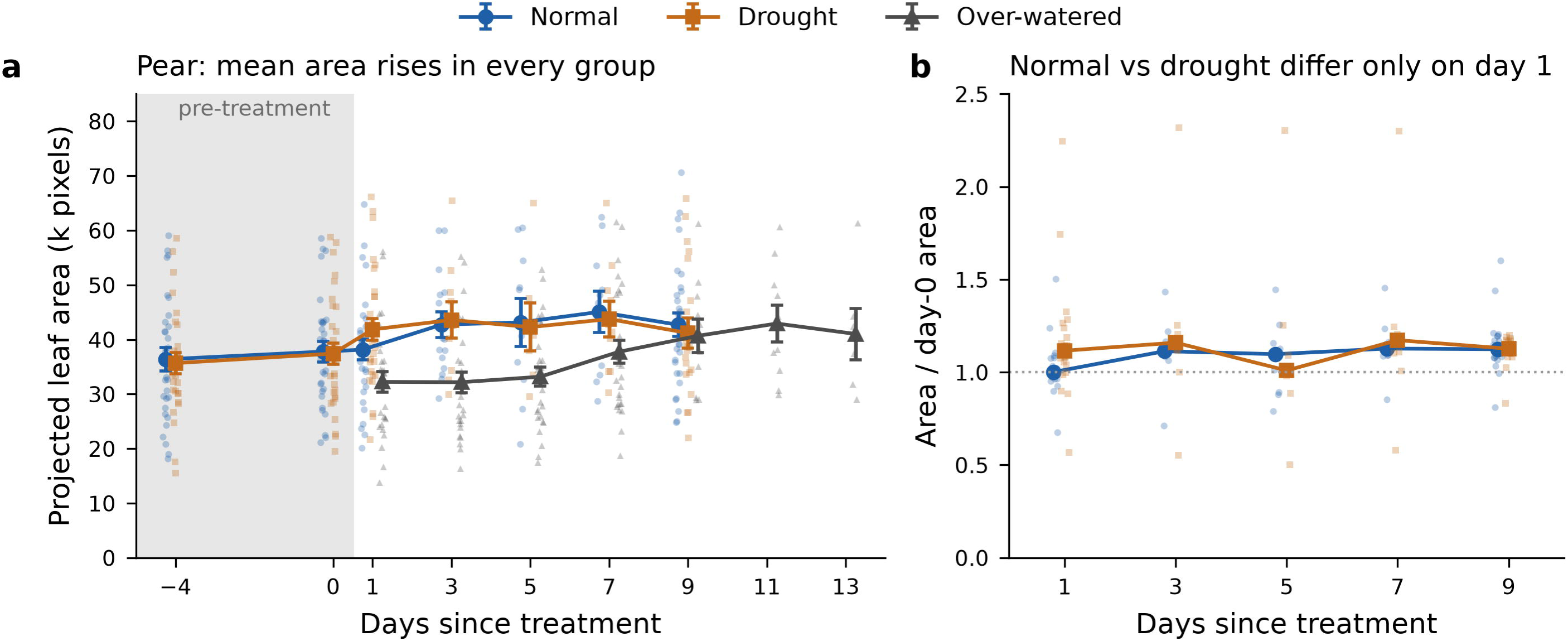
Pear projected leaf area and relative area over time.

**Fig. S4.**
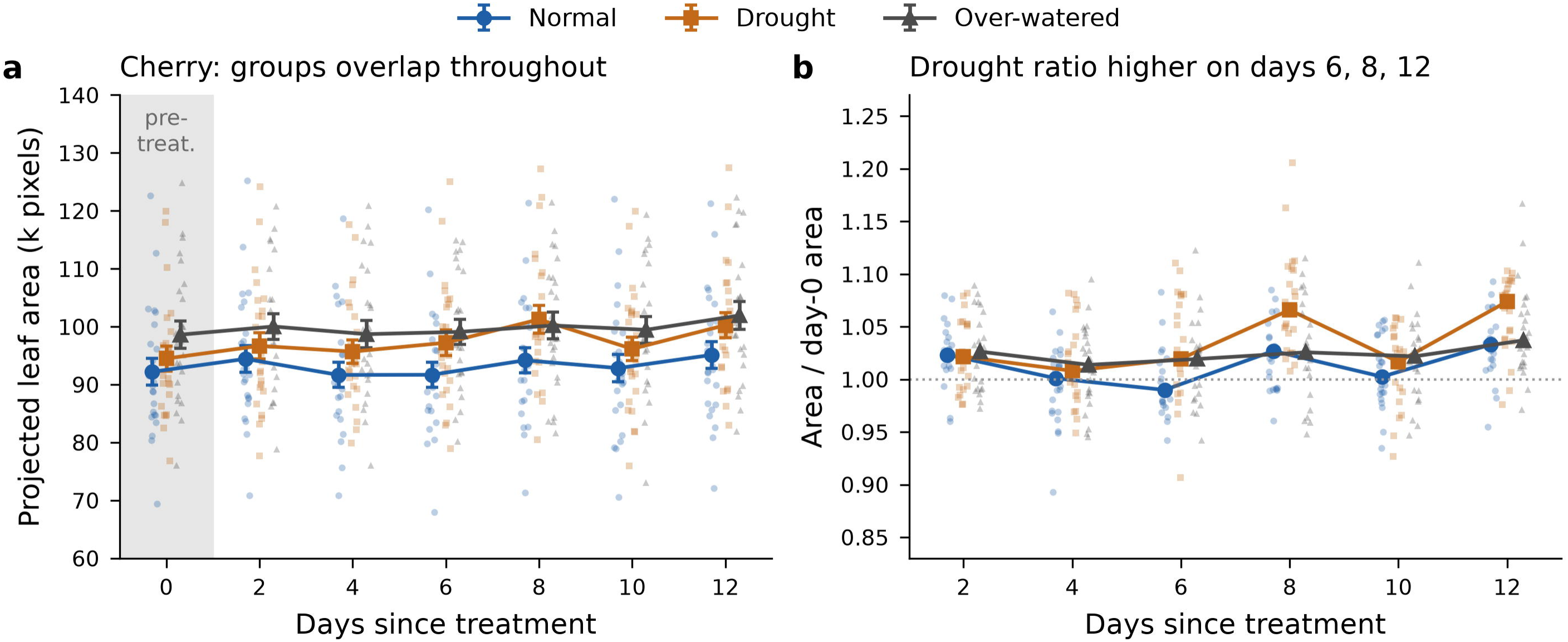
Cherry projected leaf area and relative area over time.

**Fig. S5.**
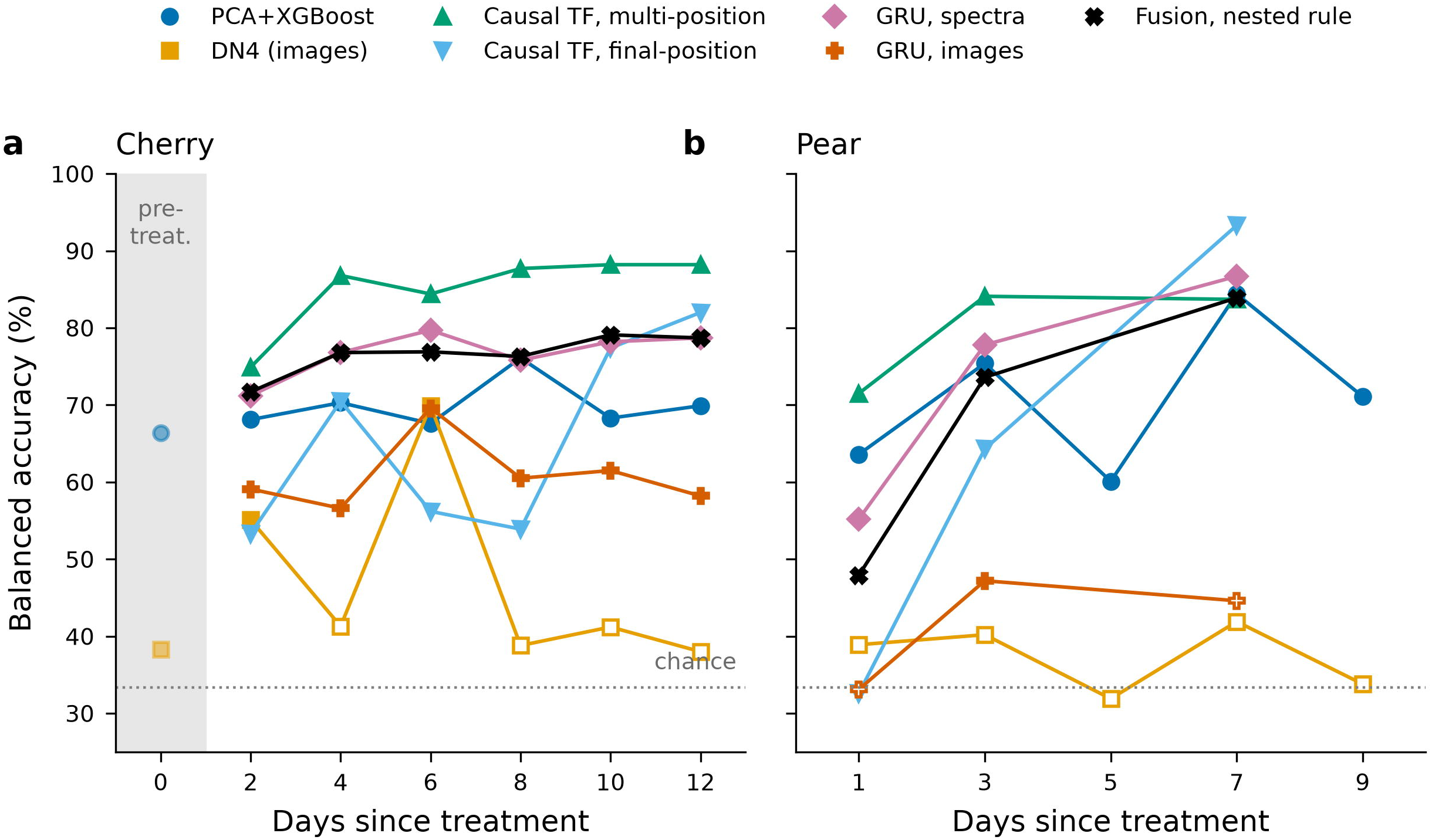
Balanced accuracy trajectories by day since treatment for all evaluated models.

**Fig. S6.**
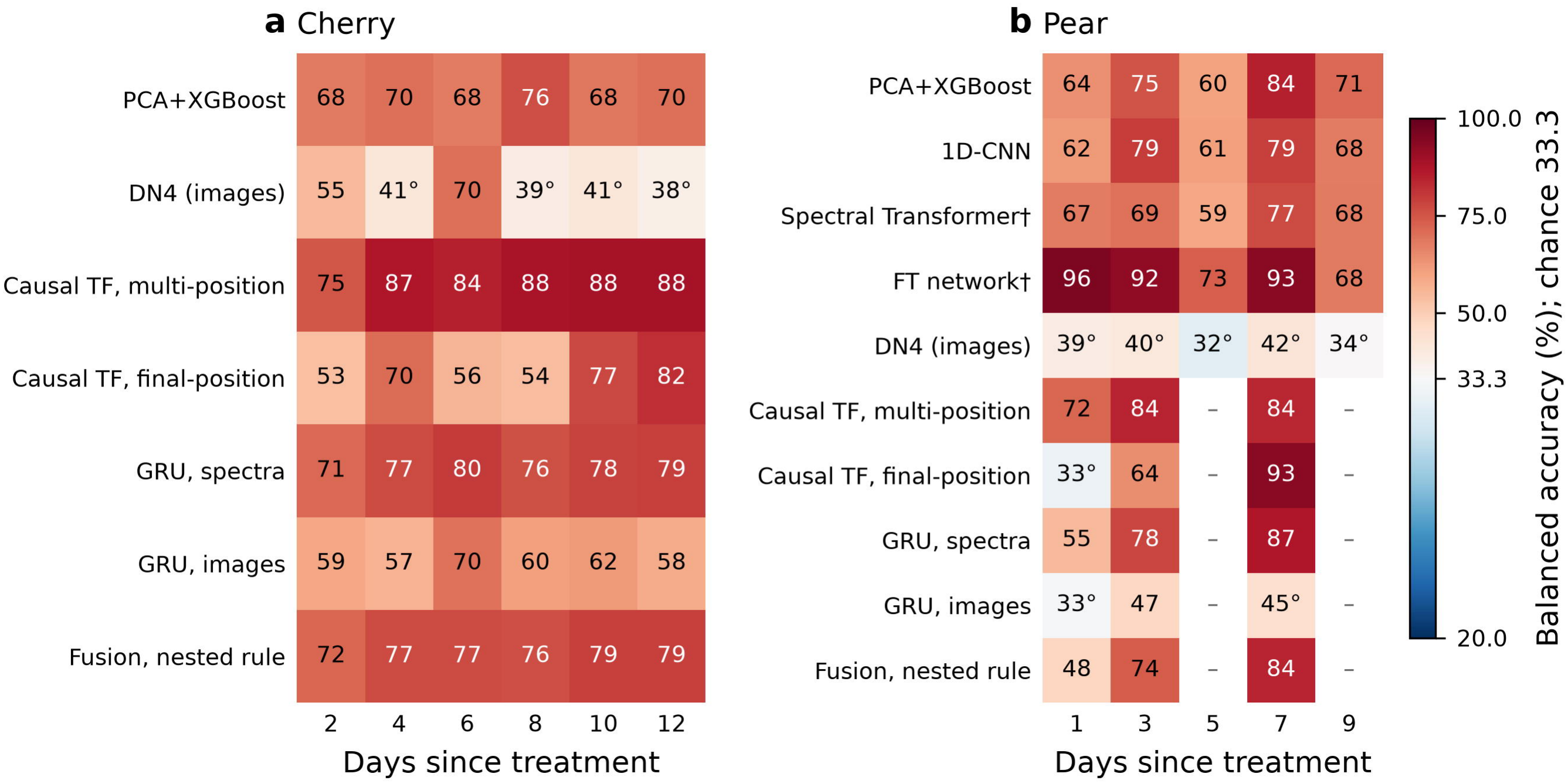
Model × day heatmap of balanced accuracy relative to chance.

**Fig. S7.**
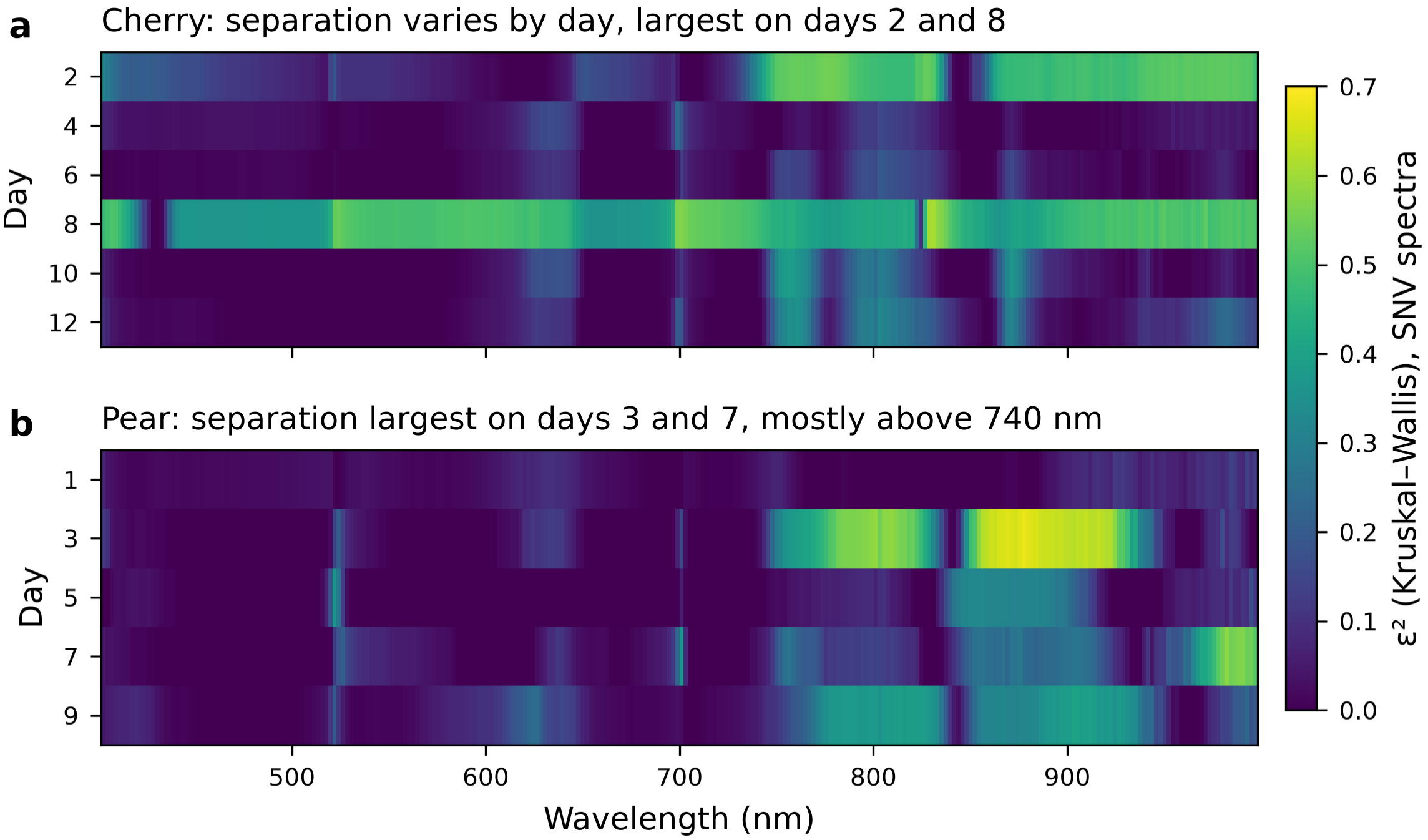
Band-wise Kruskal–Wallis ε² maps on SNV spectra across days for cherry and pear.

**Fig. S8.**
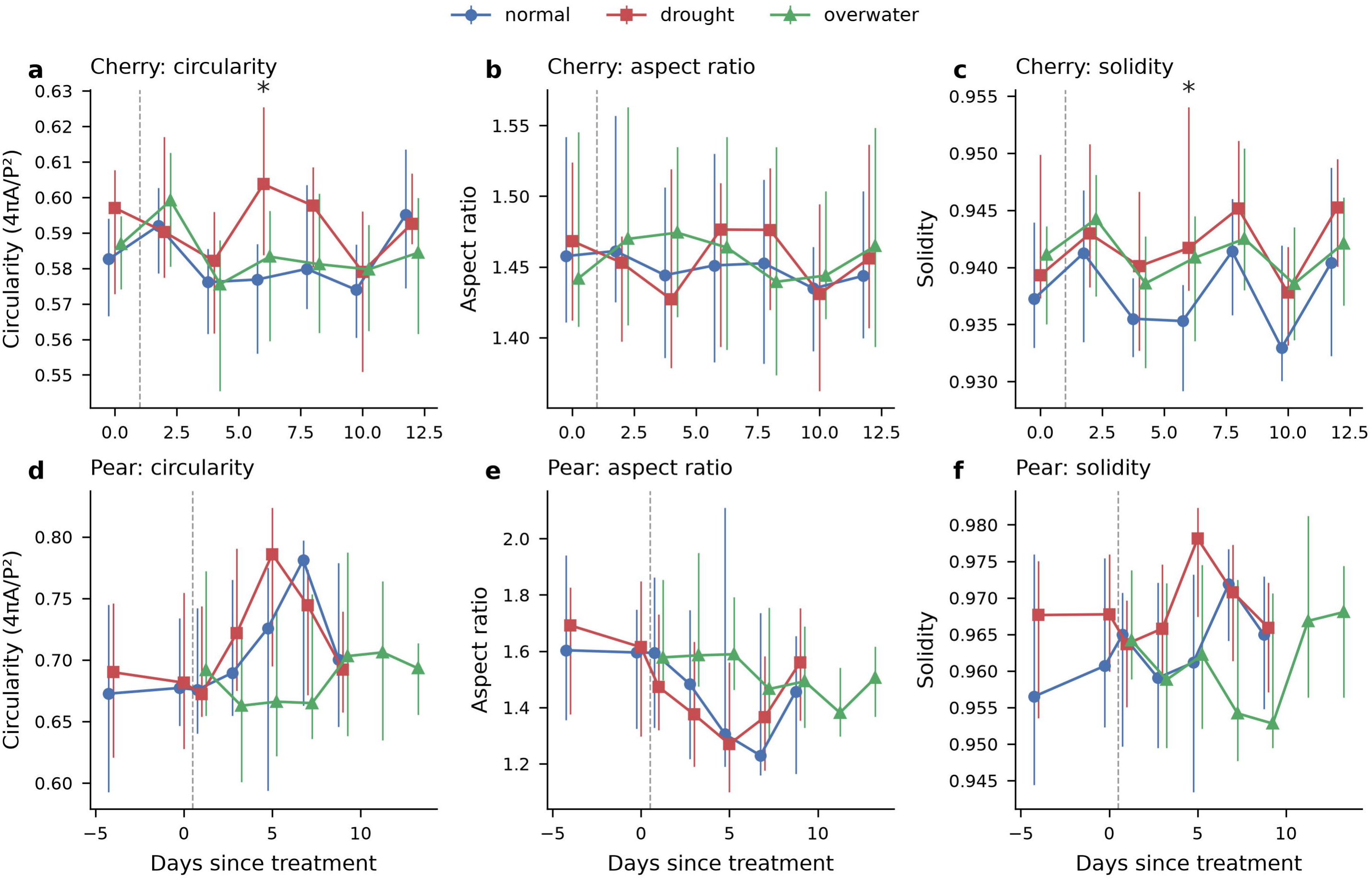
Leaf outline shape descriptors (circularity, aspect ratio, and solidity) by day since treatment.

## Acknowledgements

The authors thank Kevin Wong and Manjree Agarwal (Murdoch University) for their help in revising the manuscript.

## Author contributions

YA: conceptualization, methodology, investigation, data curation, software, formal analysis, visualization, and writing – original draft; WJ: [CRediT roles to be confirmed]; RW: supervision, funding acquisition, and writing – review & editing; HL: [CRediT roles to be confirmed].

## Conflict of interest

No conflict of interest declared.

## Funding

This work was supported by the Agriculture Science and Technology of Shandong Province [grant number 2019YO015] and the Shandong Provincial Breeding Plan [grant number 2019LZG008].

## Data availability

The input spectra and spectrally derived leaf images, SPAD and leaf water data, the sample table, fold assignments, analysis code, configuration files, training logs, per-plant out-of-fold predictions and the script that recomputes every reported accuracy from those predictions are openly available on Zenodo at https://doi.org/10.5281/zenodo.25320720 (version 5.9).

---

## Notes

### Competing Interest Statement

The authors have declared no competing interest.

